# Depression-associated BLM-s regulates adult hippocampal neurogenesis via coordinating redox, genomic, and mitochondrial homeostasis

**DOI:** 10.64898/2026.12.20.774686

**Authors:** Pei-Hsin Huang, Huei-Ru Lo, Chung-Yen Huang, Yun-Fen Hung, Cheng-Shan Kuo, Hwai-Jong Cheng

## Abstract

BLM-s (<u>B</u>CL-2-like <u>m</u>olecule, <u>s</u>mall transcript isoform), a BH3-only proapoptotic molecule, promotes apoptosis of postmitotic immature neurons during embryonic cortical development, and its deficiency causes depression-like behaviors in adult mice. However, the underlying cellular mechanisms for BLM-s-associated depression phenotypes are not known. Using both global and neural progenitor cell (NPC)-specific *Blm-s* knockout mice, we demonstrate that BLM-s deficiency in dentate gyrus (DG) NPCs alone is sufficient to induce depression-like behavior and is associated with reduced adult hippocampal neurogenesis through altered cell-cycle progression. *In vitro* analysis of DG NPCs further reveals that BLM-s deficiency results in a quiescence-biased, high-ROS transcriptional signature accompanied by lengthened G0/G1 phases. The key features of DG NPCs lacking BLM-s include elevated ROS, accumulated DNA damage, impaired glycolysis/OXPHOS metabolic adaptability with reduced ATP production, and decreased mitochondrial mass, all of which are likely due to loss of BLM-s interaction with nuclear respiratory factor 1 (Nrf1), a transcription factor orchestrating mitochondrial homeostasis and metabolic adaptation. We also found that both ROS signaling and ROS-independent processes contribute to accumulated DNA damage in BLM-s-deficient NPCs. Collectively, our findings identify a previously unrecognized non-apoptotic function of BLM-s as a cell-intrinsic modulator of adult hippocampal neurogenesis by coordinating DNA damage repair, mitochondrial biogenesis and bioenergetics, and intracellular redox response in DG NSCs/NPCs.

**Significance Statement:** Reduced adult hippocampal neurogenesis has been linked to depression, but the detailed molecular and cellular mechanisms are not entirely understood. Here we show that depression-like behavior caused by *Blm-s* deficiency is specifically associated with impaired proliferation of hippocampal NSCs/NPCs. Using adult hippocampal neural progenitor cells (AHNPCs) cultured *in vitro*, we found cellular and molecular changes in *Blm-s* mutant AHNPCs, including elevated ROS with a quiescence-prone transcriptomic signature, accumulated DNA damage, impaired glycolysis/OXPHOS adaptability with reduced ATP production, and decreased mitochondrial mass. These changes likely result from loss of BLM-s interaction with the transcription factor Nrf1. Together, our findings highlight a critical AHNPC-intrinsic role for BLM-s in coordinating genomic integrity, redox balance, and mitochondrial homeostasis to sustain adult hippocampal neurogenesis.

## Introduction

Depression is a common and complex mood disorder with a multifactorial etiology involving alterations in neural circuits, neuromodulators, immune function, and genetic factors (1–6). Among the broadly distributed brain circuits involved in mood control and its disorders, the hippocampus of the limbic system serves as a functionally important hub (7–10). One distinctive feature of hippocampal neural plasticity is the lifelong generation of new neurons from adult neural stem cells/neural progenitor cells (NSCs/NPCs) located in the subgranular zone (SGZ) of the dentate gyrus (DG). These adult-born neurons mature progressively and functionally integrate into existing local circuits, contributing to experience-dependent circuit remodeling (11–17). The observation that many effective antidepressant treatments enhance adult hippocampal neurogenesis (AHN) has contributed to the “neurogenesis hypothesis of depression”, which proposes that generating and integrating new neurons into existing DG circuits are important for appropriate mood regulation (11, 18–22). Recently, integrated multimodal studies including single-nucleus transcriptome, regional proteomics, spatial transcriptomics, and chromatin accessibility sequencing of nonmedicated humans with major depressive disorder (MDD) corroborate that MDD is associated with stalled neurogenesis caused by cellular stress, reduced metabolism, and neuroinflammation (23).

AHN arises from proliferation and maturation of radial glia-like NSCs/NPCs residing within a specialized microenvironment (neurogenic niche) in the SGZ of the DG (14, 15, 17). In response to physical and environmental demands, quiescent NSCs/NPCs become activated and enter the cell cycle to proliferate and generate neuronal progeny. Once generated, more than half of adult-born new neurons die, while the survivors undergo a series of morphological and physiological maturation stages over approximately two months in rodents before becoming fully integrated into local neural circuits (11–13). Numerous extrinsic and intrinsic factors regulate this prolonged developmental process at multiple stages. Extrinsic signals within the DG neurogenic niche, including extracellular matrix components and various neurotransmitters such as GABA, glutamate, dopamine, and serotonin, can be sensed by NSCs/NPCs to modulate their behavior in response to local environmental conditions (16, 24). Signaling molecules critical for cell-fate determination during embryonic development, including Wnt, BMP, Notch, and Sonic hedgehog, are also dynamically expressed within the adult DG neurogenic niche to modulate NSC/NPC behavior (17). By contrast, intrinsic factors that regulate AHN mostly govern NSC/NPC choices between quiescence and active proliferation via homeostatic regulation of DNA integrity, redox status, and other kinds of cellular stress (16). Notably, many depression-prone risk factors in humans have been linked to intrinsic cellular mechanisms controlling cell cycle progression, mitochondrial biology, DNA damage, and reactive oxygen species (ROS) homeostasis. For example, patients with oxidative phosphorylation (OXPHOS) disorders exhibit an increased risk of major depressive disorder (MDD) (25–28). Accumulated ROS associated with diminished glutathione (GSH) has been detected in the post-mortem prefrontal cortex of patients with MDD (29), and stress-induced activation of neuronal NADPH oxidase has been reported to promote depression-like behavior in rodents (30). Elevated DNA damage levels, potentially resulting from both oxidative stress and impaired DNA damage repair, have been repeatedly observed in patients with depression (31, 32). Together, these observations suggest that disturbances in cellular homeostasis involving oxidative stress response, mitochondrial function, and genomic integrity may provide an important mechanistic link between impaired hippocampal neural plasticity and depression.

Our previous study showed that pro-apoptotic BLM-s (<u>B</u>CL-2-like <u>m</u>olecule, <u>s</u>mall transcript isoform) is functionally involved in mood regulation (33, 34). Mice with global BLM-s deficiency (*Blm-s^-/-^* or *Blm-s* KO mice) exhibit depression-like behaviors, accompanied by reduced dendritic complexity of DG granule cells and altered neural connectivity between the ventral DG and the frontal cortex. In addition, genetic variants in the human *BLM-s* homolog gene are associated with depression (33). However, the mechanisms through which BLM-s deficiency leads to DG abnormalities and concomitant depression-like behaviors remain incompletely understood. Although programmed cell death mediated by other BCL-2 family members, including BCL-2, MCL-1, and BAX, is shown to mediate death of adult-born NPCs and immature young neurons during AHN (35–37), our previous findings suggest that BLM-s might exert non-apoptotic functions relevant to mood regulation in addition to its pro-apoptotic function in immature neurons (33).

We report here that the depression-like phenotypes of *Blm-s*^-/-^ mice are associated with decreased AHN. Using complementary *in vivo* mouse studies and *in vitro* analyses of adult hippocampal NPCs, we demonstrate that impaired AHN in *Blm-s*^-/-^ mice results from altered cell-cycle progression, elevated ROS, impaired DNA damage repair, and reduced mitochondrial mass linked to maladaptive metabolism in adult *Blm-*s^-/-^ DG NSCs/NPCs.

## Results

### The level of the stress hormone glucocorticoid is not altered in *Blm-s*^-/-^ mice

Chronic activation of the cortisol response can trigger pathological anxiety, depression, and addiction in humans (38). Enhanced glucocorticoid signaling in the mouse brain also causes depression and anxiety (39). Specifically, elevated glucocorticoid levels trigger dendritic retraction and reduced neuronal branching in the mouse hippocampus, whereas blocking the stress-induced increase of glucocorticoids prevents dendritic atrophy (40). Because DG granule cells in *Blm-s^-/-^* mice show reduced dendritic branching and depression/anxiety-like behavior, we examined glucocorticoid levels in *Blm-s^-/-^* mice. Blood glucocorticoid levels in the basal state and after acute stress were thus measured. As shown in SI Appendix, Fig. S1A, basal glucocorticoid levels and glucocorticoid levels elevated by physical constraints did not differ between *Blm-s^-/-^* and wild-type (WT) mice. Therefore, the depression-like behavior in *Blm-s^-/-^* mice is not caused by dysregulated glucocorticoid signaling.

### Decreased cell proliferation in adult *Blm-s*^-/-^ dentate gyrus

Depression could be caused by decreased AHN, so we next investigated the AHN in *Blm-s^-/-^* mice. Bromodeoxyuridine (BrdU) immunohistochemistry was performed in young adult mice (2-3 months old) that received an intraperitoneal (IP) injection of the thymidine analog BrdU to assess the birth and survival of proliferating hippocampal NSCs/NPCs in the SGZ. Analysis of *Blm-s^-/-^* mice showed decreased BrdU labeling in mice sacrificed on day 30 after 5-day low-dose (75 mg/kg body weight) BrdU labeling (Fig. 1A). Likewise, Ki-67 immunostaining, a marker expressed in the nucleus of dividing cells, showed decreased labeling in the DG SGZ of *Blm-s*^-/-^ mice (Fig. 1B). Because approximately 60-80% of adult DG newborn cells die within 1-2 months after entering mitosis (37, 41), the reduced BrdU labeling in the DG SGZ cells of *Blm-s*^-/-^ mice may result from either diminished proliferation or enhanced cell death of DG NSCs/NPCs. We therefore examined BrdU immunohistochemistry in DG from mice sacrificed 20 hours after a single high-dose intraperitoneal BrdU injection (200 mg/kg body weight). Decreased BrdU labeling and reduced Mcm2+BrdU+ cells at the DG SGZ were observed in *Blm-s^-/-^* mice (Fig. 1 C and D). Additionally, the expression levels of Mcm2 and Mcm4 transcripts, which license DNA replication origins at G1/S phase, were also decreased in *Blm-s^-/-^* neurosphere culture (see below and Fig. 2G). These data collectively suggest that the reduced number of BrdU+ (or Ki-67+) SGZ cells in BLM-s-deficient DG is due to fewer DG NSCs/NPCs recruited for active cell proliferation.

**Fig. 1.**
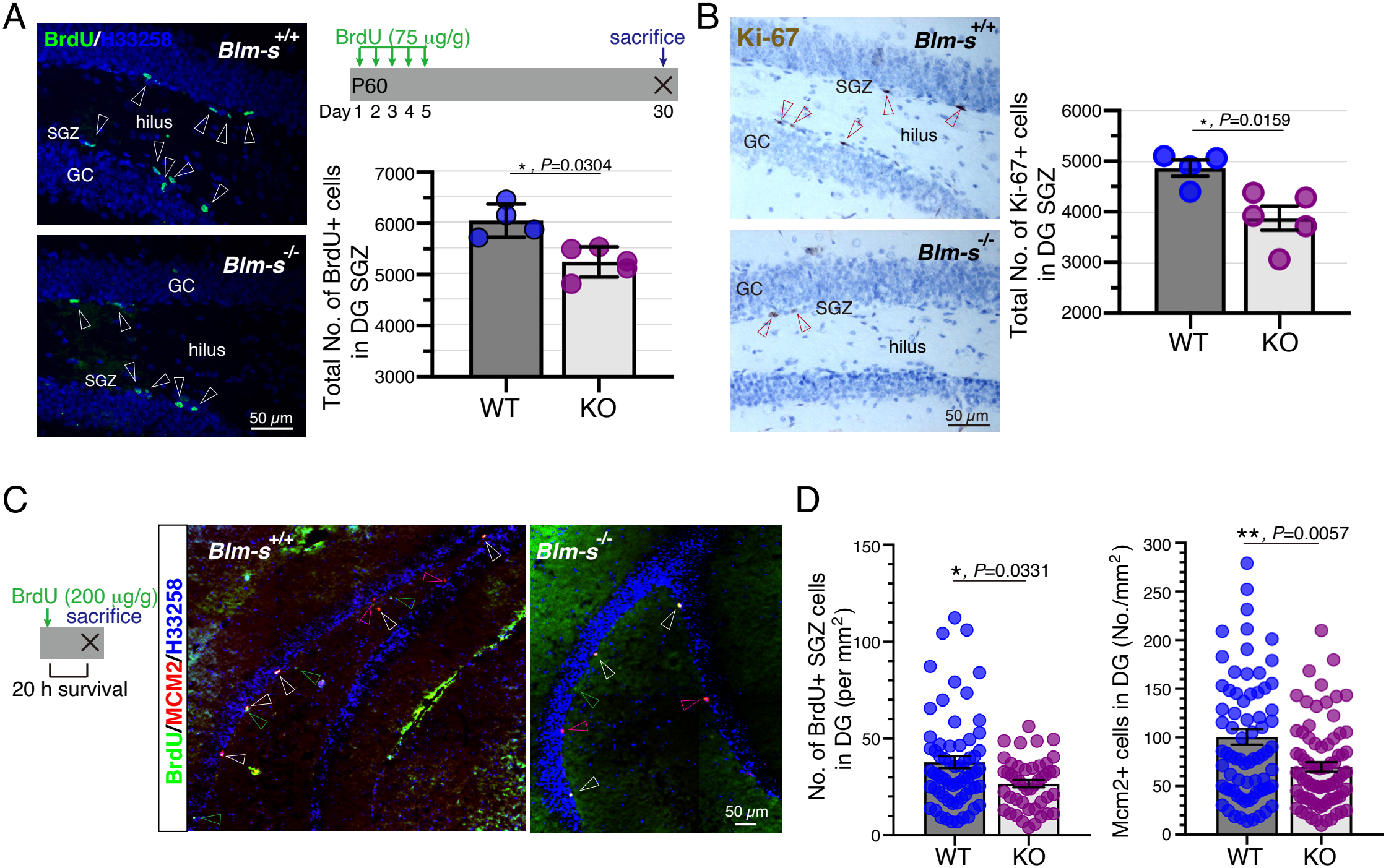
BLM-s deficiency impairs adult hippocampal neurogenesis *in vivo*. **(A)** Experimental schematic for intraperitoneal BrdU administration in WT (*Blm-s^+/+^*) and knockout (*Blm-s^-/-^*) mice (75 µg/gm once daily for 5 consecutive days and sacrifice on day 30). Representative confocal immunofluorescence images of BrdU-positive (BrdU+) proliferating cells (green) counterstained with Hoechst H33258 (blue) in the subgranular zone (SGZ) of the dentate gyrus (DG). Quantification of total BrdU+ cells in the DG SGZ shows a significant reduction in *Blm-s^-/-^* mice compared to *Blm-s^+/+^* controls. Arrowheads indicate BrdU+ cells along the SGZ. GC: granule cell layer. **(B)** Representative immunohistochemistry images of Ki-67+ proliferating cells (brown) counterstained with hematoxylin (blue) in the DG SGZ. Arrowheads indicate Ki-67+ cells. Quantitative summary of total Ki-67+ cells per DG SGZ. **(C-D)** Experimental schematic for intraperitoneal BrdU administration in *Blm-s^+/+^* and *Blm-s^-/-^* mice (a single 200 µg/gm injection with a 20-hour survival period). Representative confocal co-immunostaining of Mcm2+ proliferating cells (Mcm2, green) and BrdU+ labeled cells (red) counterstained with Hoechst H33258 (blue) in the DG SGZ (**C**). Quantification of Mcm2+ cell density and BrdU+ cell density in the DG SGZ of *Blm-s^+/+^* and *Blm-s^-/-^* mice (**D**). Two-tailed unpaired Student’s *t*-test; data represent mean ± SEM. *, *P* < 0.05; **, *P* < 0.01.

**Fig. 2.**
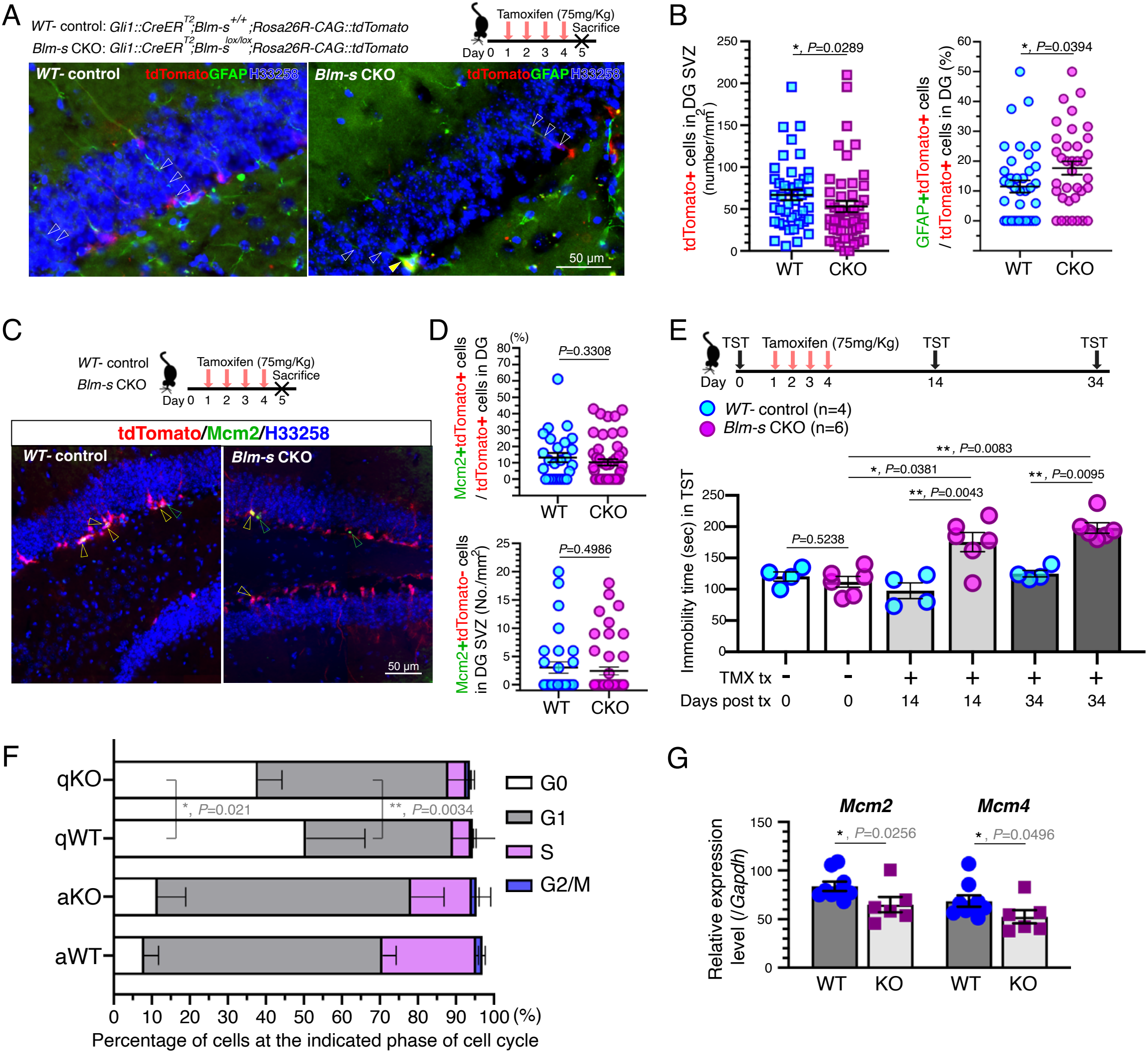
Selective BLM-s deficiency in adult hippocampal NSCs/NPCs reduces AHN and induces depression-like phenotypes (A-D) *Gli1::Cre^ERT2^; Blm-s^lox/lox^; Rosa26R-CAG::tdTomato* (*Blm-s* CKO) and WT control mice received tamoxifen (TMX, 75 mg/kg i.p. for 5 consecutive days) to selectively delete *Blm-s* in tdTomato+ adult-born neurons. Representative immunofluorescence images of tdTomato+ cells co-labeled with GFAP (**A**) or Mcm2 (**C**) and counterstained with Hoechst H33258 in the DG SGZ of WT and *Blm-s* CKO mice. Quantification of the tdTomato+ adult-born neurons and the fraction of GFAP+ tdTomato+ neural stem cells relative to total tdTomato+ cells in the DG of WT vs. *Blm-s* CKO mice (**B**). Quantification of the fraction of Mcm2+ tdTomato+ proliferating progenitor cells and the Mcm2+ tdTomato- cells in the DG of WT vs. *Blm-s* CKO mice (**D**). **(E)** Behavioral testing schedule and quantitative tail suspension test (TST) immobility time (seconds) measured at Day- 0, −14, and −34 post-tamoxifen treatment in *Blm-s* CKO (n = 6) and WT control mice (n = 4). *Blm-s* CKO mice display progressive, statistically significant increases in immobility time (two-way ANOVA with post hoc test). **(F)** Quantification of the cell cycle distribution profiles (G0/G1, S, G2/M phases) of WT and *Blm-s* KO AHNPCs. The experiments were carried out in either active proliferative status (aWT and aKO) or in quiescent states (qWT and qKO) induced by BMP-4 treatment. The results show that a higher proportion of KO AHNPCs are in the G0 and G1 phases. **, *P* < 0.01 **(G)** Relative mRNA expression levels of DNA replication machinery components Mcm2 and Mcm4 in WT and KO AHNPCs determined by qPCR (n = 6; *, *P* < 0.05).

### Selective BLM-s deficiency in Gli1-responsive adult DG NSCs/NPCs affects adult hippocampal neurogenesis and is sufficient to induce depression-like behavior

Lower BrdU incorporation and decreased Ki-67 labeling in *Blm-s^-/-^* DG suggest that BLM-s deficiency results in a smaller fraction of DG NSCs/NPCs activated for proliferation. However, whether this reflects BLM-s’ effects on DG NSCs/NPCs themselves or on the DG neurogenic niche remains unclear, as AHN can be influenced by multiple niche factors, including mature/immature neurons, astrocytes, microvasculature, and microglia (15). BLM-s proteins are detectable in cells located at the DG SGZ (33). This is further supported by acute lineage tracing of BLM-s expression in the mouse hippocampus, which showed EGFP driven by the *Blm-s* promoter colocalizing with GFAP+ NSCs/NPCs in the DG SGZ (SI Appendix, Fig. S1B).

To address the function of BLM-s in adult DG NSCs/NPCs during AHN, we acutely and conditionally deleted *Blm-s* in adult DG NSCs/NPCs by generating the *Gli1::CreER^T2^Blm-s^lox/lox^* mice (designated as *Blm-s* CKO) (SI Appendix, Fig. S1 C and D), and traced DG NSCs and their progeny with a *Rosa26R-CAG::tdTomato* (Ai14) Cre-reporter line. After 4 doses of tamoxifen (TMX) induction each day, expression of *Blm-s* protein in FACS (fluorescence-activated cell sorting)-sorted tdTomato+ cells isolated from the *Blm-s* CKO DG was much reduced (SI Appendix, Fig. S1E). The tdTomato+ cells in the CKO were also significantly reduced (Fig. 2 A and B). Immunohistochemistry quantification revealed an increase in total GFAP+ NSCs (tdTomato^+^GFAP^+^) within the tdTomato+ population in the *Blm-s* CKO compared with WT controls (Fig. 2 A and B), suggesting that more NSCs/NPCs remained quiescent when *Blm-s* is deleted. By contrast, the relative amounts of proliferating NPCs (Mcm2^+^) within BLM-s-deficient cells (tdTomato+) (Fig. 2 C and D) or BLM-s-expressing cells (tdTomato-) (Fig. 2 C and D) were comparable between WT and CKO, indicating that, once committed, cells continue to differentiate regardless of BLM-s. In addition, selective BLM-s deficiency in adult Gli1-responsive DG NSCs/NPCs caused depression-like behavior beginning around two weeks after TMX induction. Such depression-like behavior lasted for at least 34 days after TMX induction (Fig. 2E). Taken together, we conclude that BLM-s mediates depression-like behavior by regulating AHN in a cell-autonomous manner.

To fully understand how BLM-s deficiency changes the cellular and molecular properties of adult hippocampal NSCs/NPCs, we examined isolated adult hippocampal neural progenitor cells (AHNPCs) from adult WT or *Blm-s*^-/-^ mice (42). The cultured AHNPCs consist mainly of adult hippocampal NPCs, with a small proportion of quiescent NSCs, activated NSCs, and neuroblasts (SI Appendix, Fig. S2 A and B). Using these cultured DG neurospheres, we performed the following cellular and molecular assays to assess how the intrinsic properties of DG NSCs/NPCs change in the absence of BLM-s.

### Altered cell cycle progression in *Blm-s*^-/-^ DG NSCs/NPCs

Altered cell cycle regulators in AHN have been observed in animal models of depression and in the pro-neurogenic effects of antidepressant drugs. Increased expression of a CDK inhibitor p27KIP1 in the DG was associated with decreased AHN in an animal model of depression (43). Running-induced AHN induces cyclin E expression in the adult DG (44), and antidepressants stimulate AHN via decreasing p21 expression in the DG SGZ (45). Accordingly, we examined cell cycle progression in dissociated AHNPCs. Since the AHNPCs from *Blm-s* KO could form neurospheres on serial freeze-and-thaw passages, BLM-s deficiency did not affect progenitors’ ability to self-renew. The cell cycle status of AHNPCs was evaluated by co-labeling with 7-amino-actinomycin D (7-AAD, for double-stranded DNA labeling and quantification) (46) and anti-Ki-67, a marker expressed in the nucleus of dividing cells at all cell cycle phases except G0. As shown in Fig. 2F and SI Appendix, Fig. S3A, *Blm-s*^-/-^ AHNPCs had a higher proportion of cells in the G0 and G1 phases than WT cells. Notably, treatment with the NSC quiescence-inducing factor BMP4, which promotes quiescence by inducing Id4-mediated de-repression of p16 at the G1/S transition (47) (SI Appendix, Fig. S4 A-C), further increased the proportion of *Blm-s*^-/-^ AHNPCs arrested at the G1 phase (Fig. 2F). Decreased *Mcm2* and *Mcm4* mRNA in *Blm-s*^-/-^ cells (Fig. 2G) also supports dysregulated cell cycle progression at the G1-S phase in *Blm-s*^-/-^ AHNPCs, although immunoblotting of other cell cycle regulators, including p21, p27, and Cyclin B1, did not show significant changes (SI Appendix, Fig. S3B).

We also examined whether impaired AHN in *Blm-s^-/-^* mice is linked to dysregulated cell cycle progression in DG NSCs/NPCs *in vivo*. We combined BrdU IP injection in mice with EdU administration 3 hr or 20 hr after the BrdU pulse to determine S-phase length (Ts) and total cell cycle duration (Tc) (48). The proliferating cells in *Blm-s^-/-^* DG tended to have longer Ts (WT: 6.47 hr vs *Blm-s^-/-^*: 9.311 hr, Mann-Whitney U test (two-tailed), *P*= 0.0022) and longer total cell cycle duration (WT: 21.56 hr vs *Blm-s^-/-^*: 23.95 hr, Mann-Whitney U test (two-tailed), *P*= 0.0381). Taken together, BLM-s deficiency disrupts cell cycle progression in DG NSCs/NPCs, reducing cellular proliferation and, consequently, decreasing AHN in *Blm-s^-/-^* mice.

### Reduction of adaptive glycolysis activity, maximal oxidative capacity, mitochondrial membrane potential, mitochondrial mass, and intracellular ATP level in *Blm-s*^-/-^ AHNPCs

Decreased proliferative rate in *Blm-s*^-/-^ DG NPCs is likely to be associated with altered metabolic activity of these progenitors mediated by mitochondria (49, 50). We performed bioenergetic analysis using the Seahorse XFE96 flux analyzer to measure the oxygen consumption rate (OCR, indicative of OXPHOS) and lactate production (<u>e</u>xtra<u>c</u>ellular <u>a</u>cidification <u>r</u>ate [ECAR], indicative of glycolysis). Compared with WT AHNPCs, *Blm-s*^-/-^ cells showed reduced OCR after treatment with the OXPHOS uncoupler FCCP (Fig. 3 A and B), indicating impaired maximal oxidative respiratory capacity. By contrast, proton leak, non-mitochondrial-mediated oxygen consumption, and respiratory coupling efficiency were comparable between *Blm-s*^-/-^ and WT AHNPCs (SI Appendix, Fig. S5A). The lower maximal respiratory capacity in *Blm-s*^-/-^ AHNPCs suggests that mitochondrial electron transport chain (ETC) molecules are either dysfunctional or in an altered oxidation state (51). Consistent with this, we found that the respiratory complex III subunit RISP (<u>R</u>ieske iron-<u>s</u>ulfur <u>p</u>rotein) was reduced in *Blm-s*^-/-^ AHNPCs (Fig. 3C).

**Fig. 3.**
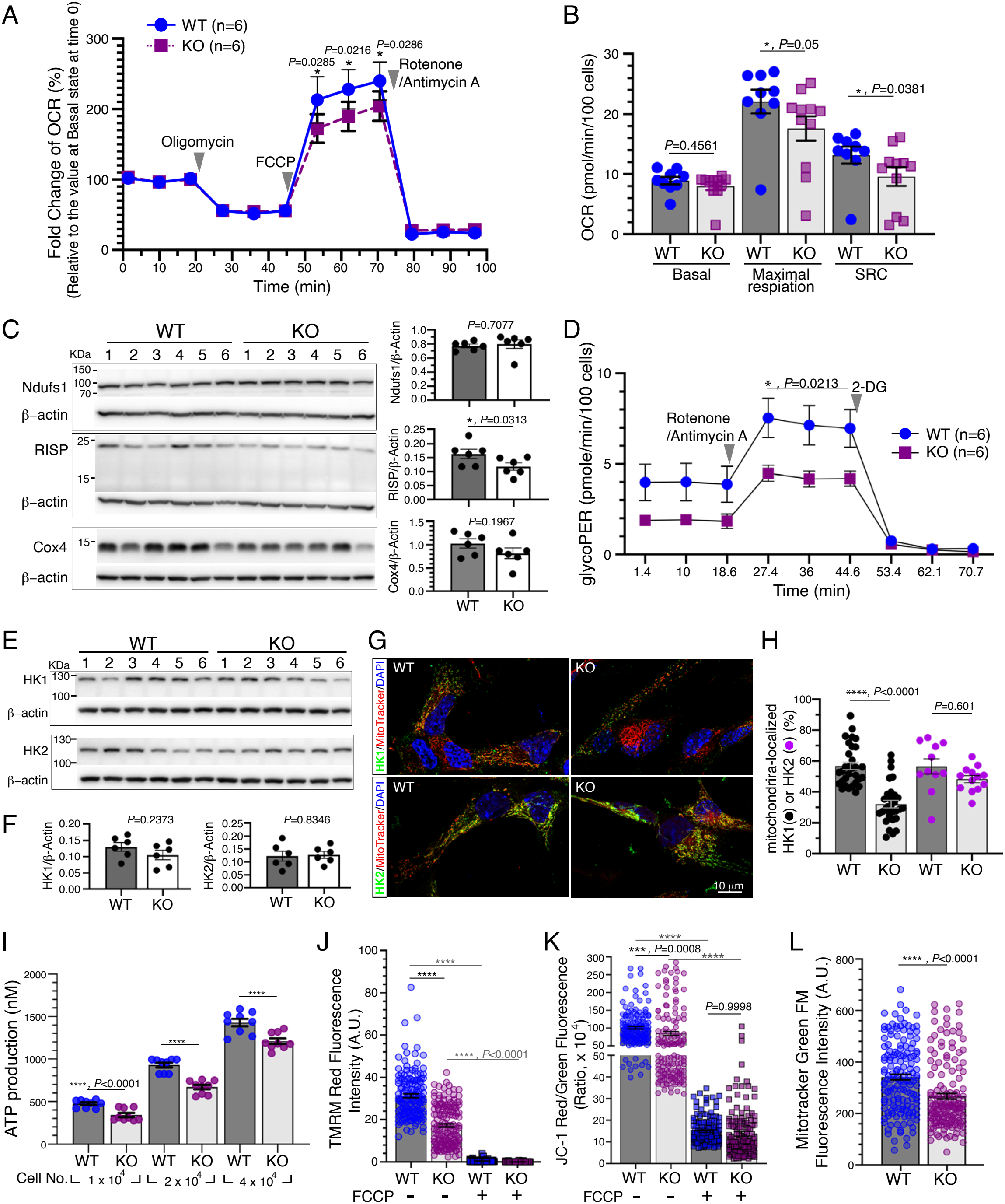
BLM-s deficiency impairs mitochondrial and glycolytic bioenergetics in AHNPCs. **(A)** OCR (Oxygen Consumption Rate) was measured by the Seahorse XF Mito Stress Test. The rate was expressed relative to the basal OCR at time 0, which was set to 100% for each group. **(B)** Absolute OCR was normalized to cell number. SRC: spare respiratory Capacity. **(C)** Western blot analysis of mitochondrial electron transport chain (ETC) subunit proteins Ndufs1 (Complex I), RISP (Complex III), Cox4 (Complex IV), and β-actin loading control in the AHNPC lysates. **(D)** Glycolytic activity was assessed by glycoPER using the Seahorse XF Glycolytic Rate Assay. **(E-F)** The expression of HK1 (Hexokinase 1) and HK2 (Hexokinase 2) in the AHNPCs was analyzed by Western blot (**E**) and quantified after normalization to β-actin (**F**). **(G-H)** High-resolution confocal immunofluorescence images and quantitative co-localization analysis of HK1 (green) or HK2 (green) with MitoTracker Red (red) and DAPI nuclear stain (blue) in AHNPCs (**G**). Colocalizations were quantified using Imaris software (**H**). **(I-L)** Measurements of mitochondrial functions in the WT and *Blm-s* KO AHNPCs: Total intracellular ATP concentration measured by luminescent ATP assay across increasing cell densities (1×10⁴, 2×10⁴, 4×10⁴ cells/well) (**I**). Mitochondrial membrane potential (ΔΨm) evaluated by TMRM red fluorescence intensity (**J**) and JC-1 aggregate/monomer ratio (**K**) under basal conditions and after treatment with the uncoupler FCCP (Trifluoro-methoxycarbonyl cyanide phenylhydrazone). Relative mitochondrial mass quantified by MitoTracker Green FM MFI per cell (**L**). Data represent mean ± SEM. *, *P* < 0.05; ***; *P* < 0.001; ****, *P* < 0.0001.

*Blm-s*^-/-^ AHNPCs tended to exhibit lower basal glycolysis, as shown by a lower ECAR value measured by the Seahorse MitoStress test (Fig. 3D and SI Appendix, Fig. S5B). After inhibition of mitochondrial respiration with oligomycin or antimycin, *Blm-s*^-/-^ AHNPCs showed compensatory upregulation of the glycolytic machinery; however, their glycolytic capacity remained significantly lower than that of WT AHNPCs (Fig. 3D and SI Appendix, Fig. S5B). Besides, immunofluorescence of hexokinase 1 (HK1), the enzyme localized in the cytoplasm and required to be bound in the mitochondria for processing glucose into the glycolytic pathway (52, 53), showed less colocalization of HK1 with mitochondria in *Blm-s*^-/-^ AHNPCs (Fig. 3 G and H) in spite of WT-comparable protein expression levels (Fig. 3 E and F). This suggests that BLM-s deficiency impairs HK1 mitochondrial trans-localization, thereby reducing the efficiency of glycolysis-mitochondrial OXPHOS coupling.

The OCR-based measurement implied lower yet non-statistically significant ATP production from oxidative phosphorylation in *Blm-s*^-/-^ AHNPCs (SI Appendix, Fig. S5A). However, the total intracellular ATP level quantified by a luminescent assay was significantly reduced in *Blm-s*^-/-^ AHNPCs (Fig. 3I). Further, *Blm-s*^-/-^ AHNPCs showed a depolarized mitochondrial membrane potential (Fig. 3 J and K) and reduced mitochondrial mass (Fig. 3L), both of which further reduce intracellular ATP in addition to compromised glycolytic activity. Collectively, BLM-s deficiency in murine adult DG NPCs is associated with reduced intracellular ATP levels, mild mitochondrial dysfunction, and diminished capacity to mount compensatory increases in glycolysis and oxidative phosphorylation in response to stress. These findings suggest impaired metabolic adaptability in *Blm-s*^-/-^ DG NPCs.

### Elevated intracellular ROS levels in *Blm-s*^-/-^ AHNPCs

An alternative explanation for the reduced maximal oxygen consumption capacity in *Blm-s*^-/-^ AHNPCs is altered ROS-mediated ETC oxidation (51). As redox signaling plays an important physiological role in neural stem cell proliferation, stemness maintenance, and fate determination (54, 55), we assessed intracellular ROS levels by quantifying ROS-induced lipid peroxidation. Immunofluorescence analysis revealed significantly higher lipid peroxidation in *Blm-s*^-/-^ cells than in WT cells, suggesting elevated intracellular ROS levels (Fig. 4A and SI Appendix, Fig. S5C). Treatment with N-acetylcysteine (NAC), a glutathione precursor and thiol-containing antioxidant, markedly attenuated this increase (Fig. 4C). Besides, BMP4-induced quiescent *Blm-s*^-/-^ and WT AHNPCs displayed higher ROS levels than their respective proliferating counterparts (Fig. 4A), consistent with previous reports that quiescent NSCs maintain relatively higher ROS levels (54). However, quiescent *Blm-s*^-/-^ AHNPCs still maintain higher intracellular ROS levels than WT cells (Fig. 4A). Because mitochondrial ETC complexes I and III are major sources of intracellular ROS during OXPHOS, we examined mitochondrial ROS in *Blm-s*^-/-^ AHNPCs. Unexpectedly, the ROS levels measured by MitoSOX were lower in *Blm-s*^-/-^ AHNPCs and did not reach the WT-comparable maximal ROS level induced by MitoPQ, which generates superoxide through redox cycling at the flavin site of complex I (56) (Fig. 4B and SI Appendix, Fig. S5D). This result indicates that *Blm-s*^-/-^ AHNPCs either have lower mitochondrial ROS levels or lower MitoSOX uptake resulting from depressed mitochondrial membrane potential (Fig. 3 J and K) and reduced total mitochondrial mass (Fig. 3L). We thus turned to explore whether the elevated ROS levels in *Blm-s*^-/-^ AHNPCs might arise from impaired antioxidant capacity or from increased ROS production through non-mitochondrial sources such as NADPH oxidase (NOX) (57). Consistent with the latter, treatment with NOX inhibitors, including GKT, VAS, DPI, and apocynin, had little effect on mitochondrial ROS (SI Appendix, Fig. S5E), but markedly reduced intracellular ROS in both *Blm-s*^-/-^ and WT AHNPCs (Fig. 4C). Nevertheless, intracellular ROS levels following NOX inhibition remained significantly higher in *Blm-s*^-/-^ AHNPCs than in WT cells (Fig. 4C), suggesting that increased NOX activity alone cannot account for the ROS elevation caused by BLM-s deficiency. Additionally, Gpx1 expression was significantly decreased in *Blm-s*^-/-^ AHNPCs (Fig. 4D). Altogether, these data indicate that NOX is the major source of intracellular ROS in DG NPCs. However, the elevated ROS levels in *Blm-s*^-/-^ DG NPCs are not attributable to mitochondrial ROS; rather, they appear to result from increased NOX-derived ROS combined with impaired antioxidant defenses attributable to decreased Gpx1 expression.

**Fig. 4.**
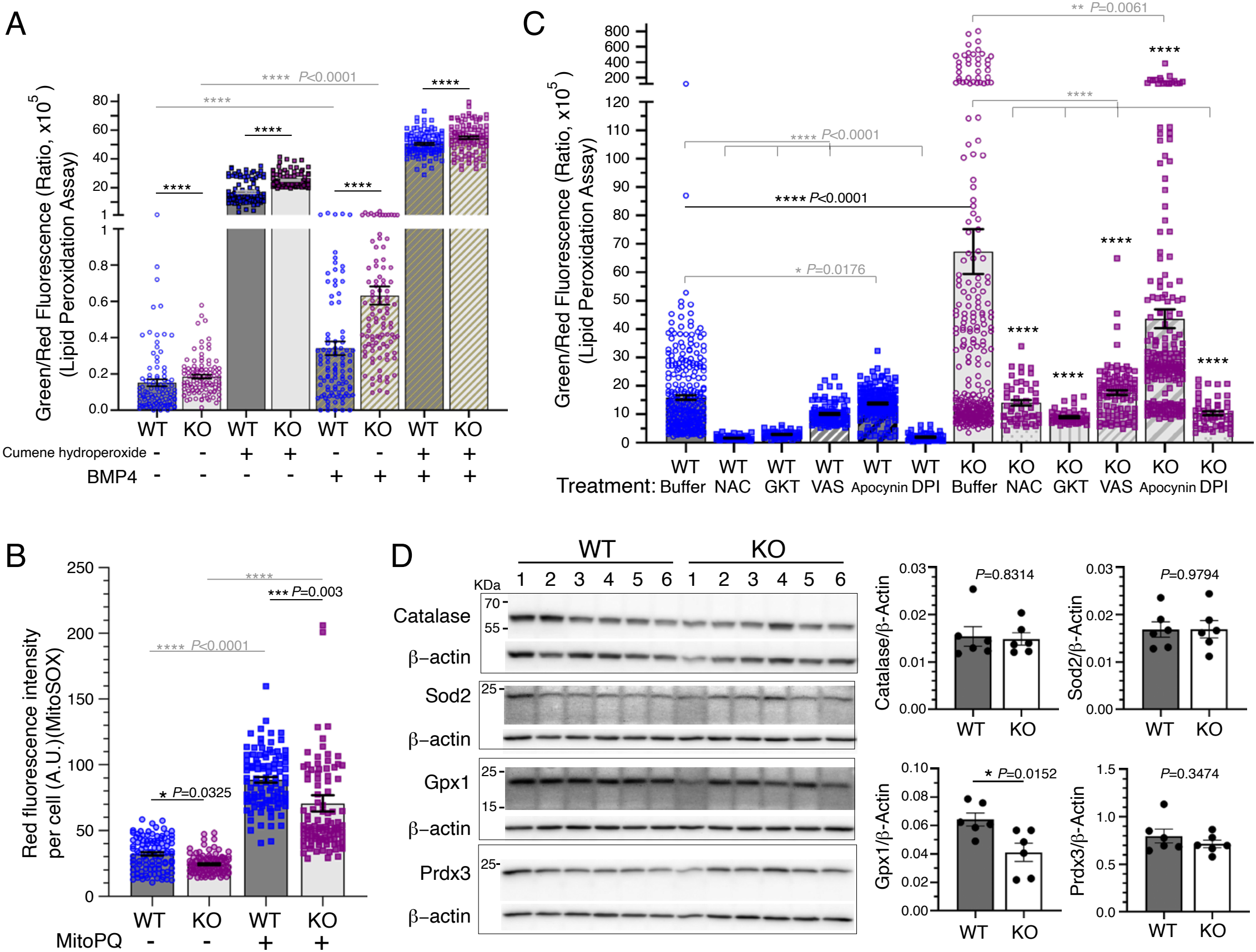
BLM-s deficiency disrupts redox homeostasis in AHNPCs. **(A)** Lipid peroxidation levels in WT and *Blm-s* KO AHNPCs under active proliferating or BMP-4-induced quiescent conditions were measured using a lipid peroxidation assay, with cumene hydroperoxide as a positive control for oxidative stress, and quantified as the green/red fluorescence ratio (×10^5^). **(B)** Mitochondrial superoxide production in WT and KO AHNPCs with or without MitoPQ treatment was assessed by MitoSOX staining and quantified as red fluorescence intensity per cell. **(C)** The effects of NAC, GKT, VAS, apocynin, and DPI treatment on lipid peroxidation in WT and KO AHNPCs were evaluated and expressed as the green/red fluorescence ratio (×10^5^). **(D)** Protein expression levels of Catalase, Sod2, Gpx1, and Prdx3 in WT and KO AHNPCs were analyzed by Western blot, with corresponding densitometric quantification. Data are presented as mean ± SEM. *, *P* < 0.05; **, *P* < 0.01; ***, *P* < 0.001 and ****, *P* < 0.0001.

### *Blm-s*^-/-^ AHNPCs reveal accumulated DNA damage that is in part uncoupled to elevated ROS

Because ROS are highly reactive oxidizing molecules that can induce DNA damage (58), we examined the extent of DNA damage and the efficiency of DNA damage repair in *Blm-s*^-/-^ AHNPCs. Global DNA damage induced by the genotoxic agent doxorubicin and its subsequent repair were quantified using the single-cell gel electrophoresis (comet) assay (59). Upon doxorubicin exposure, *Blm-s*^-/-^ AHNPCs showed significantly longer comet tails and a stronger signal of migrated damaged DNA than wild-type cells, indicating greater accumulation of DNA damage (Fig. 5 A and B). After doxorubicin withdrawal, DNA damage in wild-type AHNPCs gradually returned to basal levels within 36 hours, whereas *Blm-s*^-/-^ AHNPCs showed delayed recovery, suggesting impaired DNA damage repair (DDR) (Fig. 5 A and B). Immunostaining for phosphorylated histone H2AX at Ser139 (γH2AX), a marker of DNA damage sites (60), also revealed more and larger γH2AX-positive foci in the nuclei of *Blm-s*^-/-^ AHNPCs after doxorubicin treatment (Fig. 5 C and D). In addition, a subset of *Blm-s*^-/-^ AHNPCs showed features of DNA damage-induced senescence, as indicated by increased senescence-associated β-galactosidase activity (Fig. 5E). Together, these findings uncover BLM-s as a regulator of genome integrity by limiting DNA damage accumulation, likely through promoting efficient DNA damage repair triggered by genotoxic stress.

**Fig. 5.**
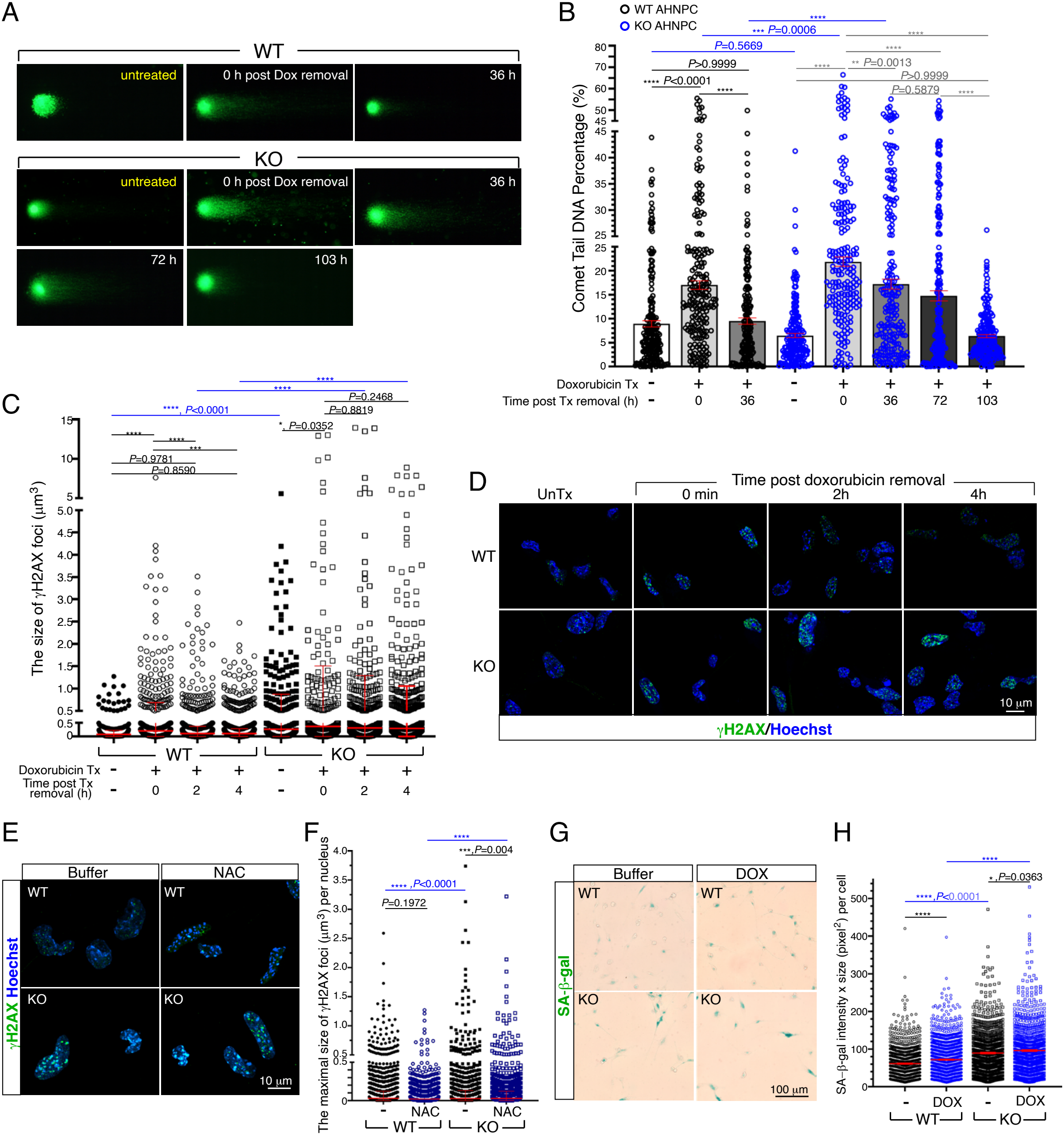
BLM-s deficiency causes DNA damage accumulation and promotes senescence-associated β-galactosidase activity in AHNPCs. **(A)** Representative comet assay images of WT and *Blm-s* KO AHNPCs following doxorubicin (DOX) treatment and recovery. WT cells were analyzed under untreated conditions and at 0 and 36 h after DOX removal, whereas KO cells were analyzed under untreated conditions and at 0, 36, 72, and 103 h after drug removal. **(B)** Quantification of the comet assay results expressed as the percentage of DNA in the comet tail. **(C-D)** The size of γH2AX foci in WT and KO cells at the indicated recovery times following DOX removal was quantified (**C**). Representative immunofluorescence images of γH2AX foci under untreated conditions and at 0, 2, and 4 h after DOX removal are shown in (**D**). **(E-F)** Representative γH2AX immunofluorescence images of WT and KO cells in the presence or absence of N-acetylcysteine (NAC) are shown in (**E**), with quantification of γH2AX foci size presented in (**F**). **(G)** Representative images of senescence-associated β-galactosidase staining in WT and KO cells under DOX treatment compared with buffer-treated basal states. **(H)** Quantification of β-galactosidase-positive cells. Data are presented as mean ± SEM. *, *P* < 0.05; **, *P* < 0.01; ***, *P* < 0.001, and ****, *P* < 0.0001.

We next investigated whether the accumulated DNA damage in BLM-s-deficient AHNPCs is primarily driven by elevated ROS. Treatment of AHNPCs with the ROS scavenger NAC reduced γH2AX foci in both genotypes (Fig. 5 C and D), indicating that ROS indeed contribute to DNA damage in AHNPCs. However, the reduction was significantly greater in WT than in *Blm-s*^-/-^ AHNPCs (Fig. 5 C and D). Together, these data indicate that although ROS contributes to DNA damage, DNA damage accumulation in *Blm-s*^-/-^ AHNPCs is partly independent of ROS and likely reflects BLM-s’ role in maintaining genome stability via other non-ROS processes.

### BLM-s deficiency shifts AHNPCs toward a quiescent-prone, high-ROS-associated transcriptional state

To address the overall impact of BLM-s deficiency upon DG NSCs/NPCs at the molecular level, we performed transcriptomic profiling of proliferating wild-type and *Blm-s*^-/-^ AHNPCs derived from 3-month-old mice. Differential expression analysis identified 98 significantly upregulated (1.5-fold change, adjusted *p* value <0.05) and 63 significantly downregulated genes in *Blm-s*^-/-^ AHNPCs relative to WT control. Among the most significantly down-regulated transcripts were genes involved in neurodevelopment (e.g. *Runx3*) (61), Wnt signaling (e.g. *Rnf43*) (62), and TRPC channel activity (e.g. *Xntrpc*) (Fig. 6A). Additional differentially expressed genes (DEGs) included those implicated in cell-cell adhesion and communication (*Pcdhb12*, *Pcdhgb5*, *Pcdhgb7*, *Pcdhga11*, *Pcdha4, Epb41l3*) (63) and in neurodegenerative diseases (*Lrrtm2*, *Ebf3*) (Fig. 6A). Functional enrichment analysis using Gene Ontology (GO) and Kyoto Encyclopedia of Genes and Genomes (KEGG) pathway analysis of DEGs revealed coordinated upregulation of genes associated with mitochondrial ETC/OXPHOS and broad downregulation of transcripts involved in RNA processing and DNA replication (Fig. 6 B and C). The interactome for upregulated DEGs in *Blm-s*^-/-^ AHNPCs identified 9 highly interconnected GO biological processes centering around aerobic respiration involving mitochondrial ETC/OXPHOS coupled with ATP generation (SI Appendix, Fig. S6A). The interactome for downregulated DEGs in *Blm-s*^-/-^ AHNPCs is enriched for GO clusters involved in regulation of DNA replication and in positive regulators of DNA damage repair (Fig. 6D), both of which were in agreement with the impaired proliferation of adult DG NSCs/NPCs in *Blm-s*^-/-^ mice and the defective DNA damage repair observed in BLM-s-deficient AHNPCs.

**Fig. 6.**
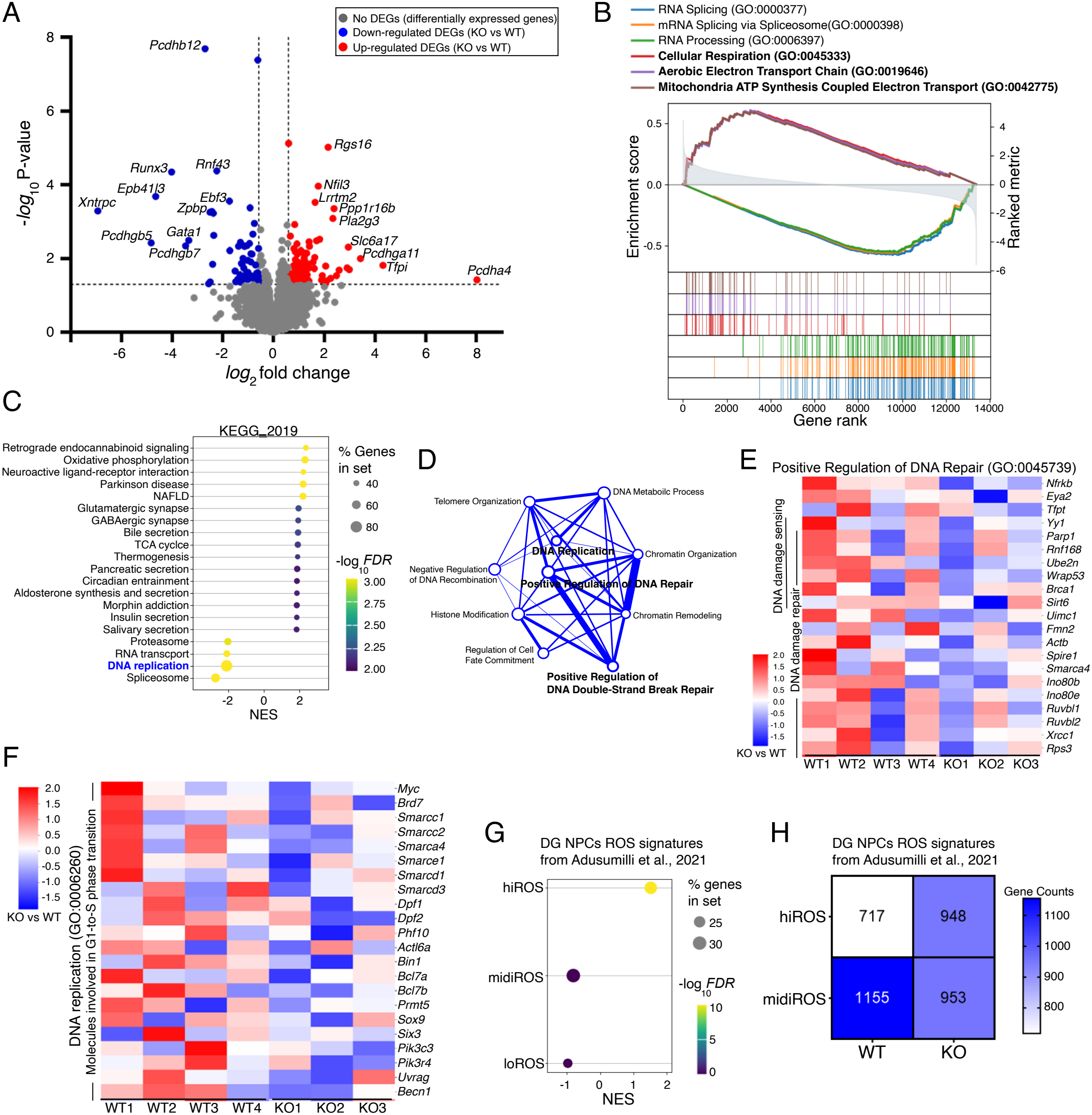
Transcriptomic profiling demonstrates BLM-s deficiency shifts AHNPCs toward a high ROS-associated quiescent stem cell signature. **(A)** Transcriptomic profiling of actively proliferating WT and *Blm-s* KO AHNPCs derived from 3-month-old mice. Volcano plot showing differential gene expression in KO versus WT AHNPCs. Red and blue dots label upregulated and downregulated genes that meet the plotting thresholds, respectively; gray dots label those genes that do not. Dashed vertical lines indicate log₂ fold-change thresholds of −0.75 and +0.75, and the dashed horizontal line indicates a nominal P-value threshold of 0.05. The most differentially expressed genes in KO AHNPCs are representatively indicated. **(B)** Gene set enrichment analysis (GSEA) plots for selected Gene Ontology (GO) terms, showing positive enrichment of cellular respiration, aerobic electron transport, and mitochondrial ATP synthesis programs and negative enrichment of RNA splicing and processing programs in KO AHNPCs. Genes were ranked by the Wald statistic for the KO-versus-WT comparison. Vertical ticks indicate gene-set members within the ranked list. **(C)** GSEA dot plot of selected KEGG_2019 pathways. The horizontal axis shows the normalized enrichment score (NES). Dot size indicates the percentage of genes in the set, and color represents −log_10_(FDR q-value). Positive and negative NES values indicate enrichment in KO and WT AHNPCs, respectively. **(D)** Enrichment-map network of negatively enriched GO terms associated with DNA replication, DNA repair, and chromatin regulation. Nodes represent gene sets, and edge thickness reflects the extent of shared gene membership. **(E–F)** Heatmaps of selected genes involved in positive regulation of DNA repair (E) and DNA replication and G1-to-S phase transition (**F**). Rows represent genes and columns represent individual samples. Log1p-transformed normalized expression values were scaled by row, with red and blue indicating relatively higher and lower expression, respectively. **(G)** GSEA of the high-ROS (hiROS), intermediate-ROS (midROS), and low-ROS (loROS) neural precursor cell signatures (as identified by Adusumilli et al., 2021). Dot size indicates the percentage of genes in the set, and color represents −log_10_(FDR q-value). **(H)** Gene-overlap matrix comparing WT- and KO-associated expression profiles with either the hiROS and midROS signatures (as described by Adusumilli et al., 2021). Numbers and color intensity indicate the number of overlapping genes.

To further resolve the impact of BLM-s deficiency on AHNPCs, we investigated transcripts that mark critical cellular processes including cell cycle, DNA replication, DDR, ETC/OXPHOS, glycolytic pathway, and ROS regulation. *Blm-s*^-/-^ AHNPCs showed coordinated reduced expression of transcripts regulating DDR (Fig. 6E), G1-to-S transition (Fig. 6F), RNA processing and stability (SI Appendix, Fig. S6B). Transcripts involved in mitochondrial ETC were generally upregulated in *Blm-s*^-/-^ AHNPCs (SI Appendix, Fig. S6C), while those involved in the glycolytic pathway tended to be mildly decreased (SI Appendix, Fig. S6D). To investigate whether the transcriptomic alterations in *Blm-s*^-/-^ AHNPCs resembled the previously defined ROS-associated neural stem cell states, we re-performed gene set enrichment analysis (GSEA) using the reported high-ROS (hiROS), moderate-ROS (midROS), and low-ROS (loROS) gene signatures derived from adult hippocampal neural stem cells (54). As shown, the hiROS gene signature was significantly enriched in *Blm-s*^-/-^ AHNPCs, whereas the midROS and loROS signatures demonstrated weak negative enrichment (Fig. 6G). Consistent with this, overlap matrix analysis of differentially expressed genes distinguishing the midROS and hiROS states (54) revealed that WT AHNPCs more closely resembled the midROS transcriptional state, whereas *Blm-s*^-/-^ AHNPCs showed greater similarity to the hiROS-associated profile (Fig. 6H). Together with elevated ROS levels and reduced proliferation linked to altered cell cycle progression in *Blm-s*^-/-^ AHNPCs, these findings suggest that BLM-s deficiency shifts DG NPCs toward a high ROS-associated transcriptional state, which is characteristic of a relatively quiescent NSC population.

### BLM-s interacts with Nrf1, a critical regulator of mitochondrial biogenesis, redox response, and DNA damage repair

Given the reduced mitochondrial mass observed in *Blm-s*^-/-^ AHNPCs (Fig. 3L), we investigated whether an imbalance between mitochondrial biogenesis and mitophagy underlies this phenotype. Because the protein level of the mitochondrial outer membrane protein Tom20 was comparable between *Blm-s*^-/-^ and WT cells (Fig. 7A), enhanced mitophagic degradation is less likely to account for the reduced mitochondrial content in *Blm-s*^-/-^ AHNPCs. Consistently, mitophagy that was quantified by the colocalization of MitoTracker and LysoTracker signals in proliferating AHNPCs was unchanged in *Blm-s*^-/-^ cells relative to WT (Fig. 7B). We therefore turned to examine mitochondrial biogenesis, which is primarily governed by the Nrf1(nuclear respiratory factor 1)-Tfam signaling axis in most cell types (64, 65). In parallel, our yeast two-hybrid screen identified Nrf1 as a BLM-s-interacting protein (Fig. 7C), and this interaction was confirmed by an *in vitro* co-immunoprecipitation assay (Fig. 7D) and immunofluorescence colocalization in a few subdomains of the nucleus (Fig. 7E). A stable complex composed of Nrf1 homodimers and BLM-s is also predicted by AlphaFold3 modeling (66) (SI Appendix, Fig. S7A). Given that BLM-s deficiency does not affect Nrf1 transcript or protein expression in AHNPCs (SI Appendix, Fig. S7 B and C), we infer that BLM-s interaction with Nrf1 does not affect Nrf1 transcription or protein stability. Because Nrf1 is a key pioneer transcription factor regulating multiple biological processes including mitochondrial biogenesis, redox response, DNA replication, and DNA damage repair, all of which happen to be the differentially regulated genes targeted by BLM-s deficiency, we focused on comparing the expression of gene transcripts targeted by Nrf1 between *Blm-s*^-/-^ and WT AHNPCs. As shown in Fig. 7F, the differentially expressed genes caused by BLM-s deficiency showed high overlap with the top 10 KEGG pathways relevant to Nrf1-targeted genes (67), particularly those biological processes involving OXPHOS, cell cycle, and DNA damage repair. Collectively, these findings suggest that the diverse biological processes affected by BLM-s deficiency likely reflect altered Nrf1 function due to loss of its interaction with BLM-s.

**Fig. 7.**
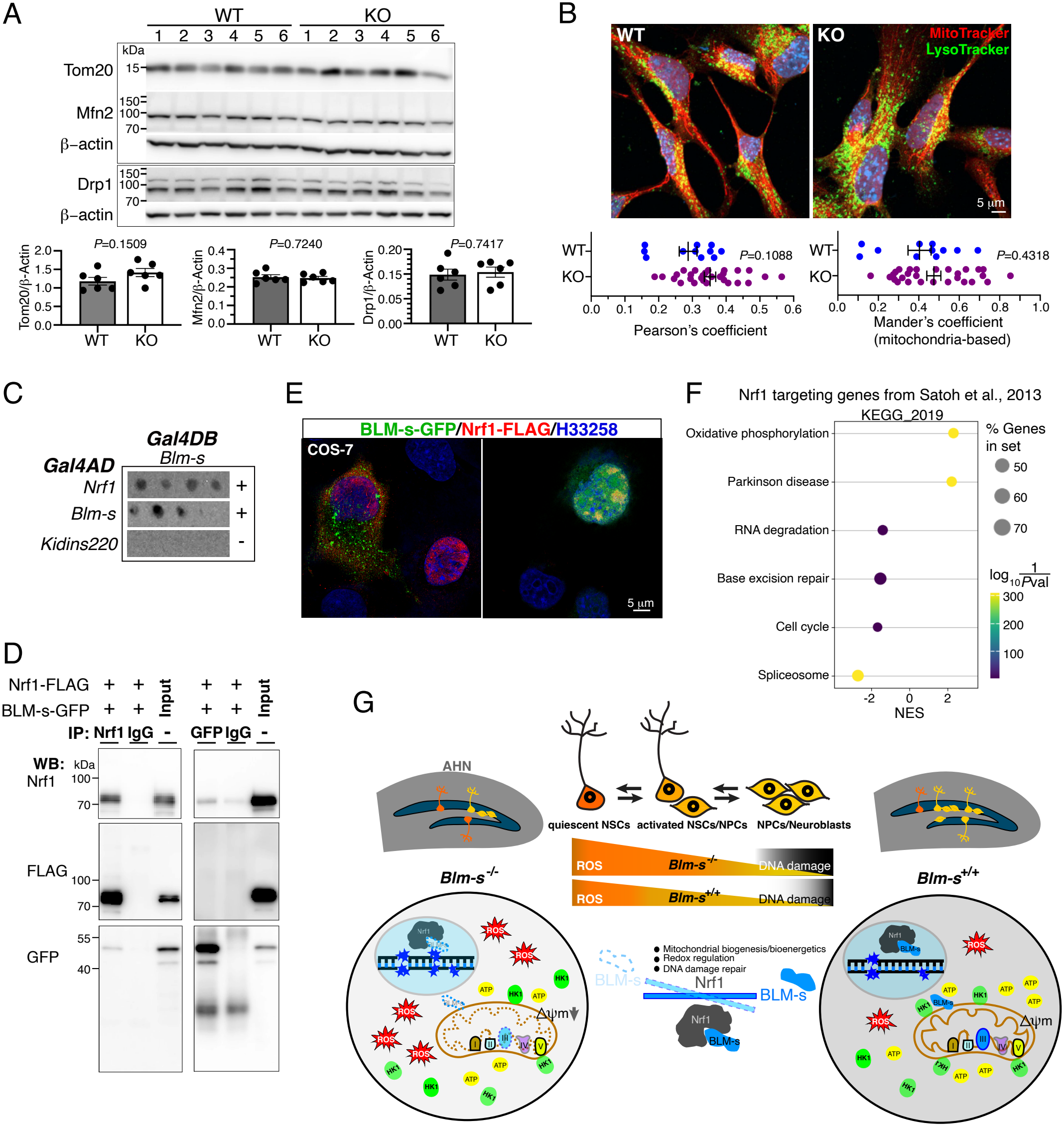
BLM-s interacts with Nrf1 and is linked to Nrf1-targeted transcriptional changes involving mitochondrial content and genomic integrity. **(A)** Western blot analysis of mitochondrial outer membrane protein Tom20, mitochondrial fusion protein Mfn2, mitochondrial fission protein Drp1, and β-actin loading control in WT and *Blm-s* KO AHNPCs. **(B)** Colocalization of mitophagy measured by MitoTracker Red and LysoTracker Green co-localization in proliferative WT and KO AHNPCs. **(C)** Yeast two-hybrid screen identifying Nrf1 (nuclear respiratory factor 1) as a physical interaction partner of BLM-s. Kidins220 serves as a negative control; while BLM-s serves as a positive control. (D) *In vitro* co-immunoprecipitation (co-IP) assay in co-transfected COS cell lysates. Immunoprecipitation with anti-Nrf1 antibody or anti-GFP antibody followed by immunoblotting (WB) with anti-Nrf1, anti-GFP or anti-FLAG confirms specific protein-protein interaction between BLM-s-GFP (∼47 kDa) and Nrf1-FLAG (∼70 kDa). **(E)** Subcellular partial co-localization of BLM-s-GFP (green) and Nrf1-FLAG (red) in transfected COS-7 cells. Blue: H33258-stained nucleus. **(F)** GSEA of the selected KEGG_2019 pathways targeted by the Nrf1 transcription factor (as described in Satoh et al., 2013), evaluated via the comparison between KO and WT AHNPC transcriptomics. The displayed pathways include oxidative phosphorylation, Parkinson disease, RNA degradation, base excision repair, cell cycle, and spliceosome. The horizontal axis shows the normalized enrichment score (NES), with positive and negative values indicating enrichment in KO and WT AHNPCs, respectively. Dot size indicates the percentage of genes in the set, and color represents −log_10_(*P* value). (G) Graph summary of the cellular processes affected by BLM-s deficiency, likely through its loss of interaction with Nrf1, in DG NSCs/NPCs.

## Discussion

Decreased AHN is well recognized as a key factor underlying depressive mood disorder (11, 23). Consistent with this view, BLM-s-deficient mice exhibit impaired AHN and depression-like behavior. Accumulating evidence suggests that depression-associated risk genes (e.g., *SIRT1* (68), *TCF4* (69), and *BDNF* (70)) may converge on adult hippocampal neurogenesis by biasing neural stem/progenitor cells away from the adaptive quiescence-to-activation transition and toward impaired cell-cycle entry, mitochondrial stress, and maladaptive redox signaling. In line with this framework, BLM-s deficiency intrinsically impairs dentate gyrus NSCs/NPCs by predisposing them to a deeper quiescence through coordinated alterations in antioxidant buffering capacity, DNA damage repair, and cellular metabolism involving glycolysis, mitochondrial bioenergetics, and biogenesis.

Low energy production, high oxidative stress with redox imbalance, and dysfunctional mitochondria in brain cells are frequently reported pathophysiological alterations in major depressive disorder (71, 72). In this study, we dissect these issues in the context of AHN. First, we show that BLM-s deficiency predisposes DG NPCs to higher ROS levels, accompanied by a quiescent-prone transcriptional signature. The cellular redox state is a critical determinant of NSC/NPC fate: reducing conditions stimulate adult NPC proliferation, while mild oxidation favors quiescence (68, 73). In addition, driving quiescent stem cells into proliferation requires a transient burst of ROS in DG NSCs/NPCs (54, 55). Accordingly, we reason that higher ROS levels not only prime *Blm-s*^-/-^ DG NSCs/NPCs in a deeper quiescent state but also make the differential ROS burst required for quiescent NSC/NPC activation more difficult, thereby resulting in reduced cell cycle entry with the consequence of attenuated AHN in *Blm-s*^-/-^ mice. Second, BLM-s deficiency causes dysfunctional mitochondria in DG NPCs. We showed that BLM-s deficiency compromises maximal mitochondrial respiration capacity by lowering RISP, a critical catalytic subunit of complex III (CIII) that is highly vulnerable to ROS-mediated degradation (74). Decreased RISP expression in *Blm-s*^-/-^ DG NPCs is further supported by their inability to generate WT-comparable maximal ROS after MitoPQ stimulation, which donates electrons at the flavin site of complex I upstream of CIII. Third, *Blm-s*^-/-^ DG NPCs persistently show lower ATP levels. One possible explanation is that decreased CIII subunit-RISP in *Blm-s*^-/-^ DG NPCs results in depolarized mitochondrial membrane potential, which in turn limits ATP synthesis via ETC complex V. Additionally, maladaptive glycolysis, inefficient glycolysis-OXPHOS coupling due to impaired mitochondrial translocation of HK1, and reduced mitochondrial mass in *Blm-s*^-/-^ DG NPCs further exacerbate the decline in ATP production. Given that activation of quiescent NSCs and early lineage progression require efficient mitochondrial oxidative metabolism, particularly an intact ETC and OXPHOS system (75), we envision that dysfunctional glycolysis-OXPHOS in *Blm-s*^-/-^ DG NSCs/NPCs could compromise the metabolic reprogramming required for quiescent NSC activation, further limiting cell-cycle entry and reducing cell proliferation during AHN.

We observed that DNA break clusters were detectable in both WT and *Blm-s*^−/−^ AHNPCs, even under unperturbed proliferative conditions. This observation is consistent with a previous study demonstrating that DNA double-strand breaks exist in NSCs/NPCs to maintain NSC status (76). Notably, both the DNA damage response (76, 77) and redox signaling (54, 55) play critical roles in maintaining neural stem cell stemness. These two processes are intricately linked through a bidirectional regulatory loop: ROS induces genomic lesions, while DNA damage response pathways involving ATM and PARP1 modulate cellular redox homeostasis (58, 77, 78, 79). Our study confirms that DNA damage in DG NPCs could arise from ROS generation. We further corroborate that intracellular ROS in DG NPCs, irrespective of genotype, is generated predominantly by NADPH oxidase (57). Additionally, our study suggests that elevated ROS levels in *Blm-s*^-/-^ DG NPCs may result from the interplay between impaired Gpx1-mediated antioxidant defense and a senescence-associated DNA damage response that, in turn, reinforces ROS-mediated pathways (80). In summary, the accumulation of DNA lesions resulting from elevated ROS levels and other yet-to-be defined ROS-independent processes in *Blm-s*^-/-^ DG NSCs/NPCs is expected to activate DNA damage checkpoints and delay cell cycle progression (81). Thus, impaired AHN in *Blm-s*^-/-^ mice could arise from the combined effects of elevated ROS, dysregulated glycolysis-OXPHOS, and persistent DNA damage.

Loss of BLM-s in DG NPCs appears to broadly affect transcripts across multiple biological processes, which include RNA processing, ribosome biogenesis, mitochondrial ETC/OXPHOS, DDR, and DNA replication. Given that the integrated stress response (ISR) was not over-activated in *Blm-s*^-/-^ DG NPCs (SI Appendix, Fig. S7 C and D), most of the transcriptomic alteration in *Blm-s*^-/-^ NPCs may represent an adaptive homeostatic response toward *Blm-s*^-/-^-associated defects manifested as impaired AHN, accumulated DNA damage, mitochondrial dysfunction, and elevated ROS. For example, the markedly upregulated *RNase4* (82) and the downregulated *Rnf43* transcripts, a negative regulator of Wnt signaling critical for AHN (62), may reflect a compensation to oppose the neurogenic deficit caused by BLM-s deficiency. Likewise, the global upregulation of transcripts encoding ETC/OXPHOS components in proliferating *Blm-s*^-/-^ AHNPCs reflects a response to bioenergetic stress from reduced intracellular ATP levels and decreased ETC subunit levels. Beyond the homeostatic response, we further disclose that BLM-s deficiency likely exerts its broad transcriptomic effects through loss of its interaction with Nrf1, a key pioneer transcription factor mediating mitochondrial biogenesis, metabolism, and chromatin modification linked with redox response and DDR (64, 65, 83, 84). Notably, Nrf1 has been shown to play a pivotal role in orchestrating innate immunity with senescence (85), in redox transcriptional activation in cerebral angiopathy (86), and in cell proliferation of retinal progenitor cells via Nrf1-mediated mitochondrial biogenesis (87). Specifically, the schizophrenia-risk variant rs1399178 has been shown to alter Nrf1 binding profiles (88). The dynamic formation of a BLM-s-Nrf1 protein complex within distinct nuclear subdomains suggests that BLM-s may fine-tune Nrf1-dependent transcriptional programs to coordinate mitochondrial function and metabolism with DDR and redox responses in DG NSCs/NPCs.

BCL-2 family members participate not only in life-and-death decisions but also in multiple non-apoptotic biological processes, including cell cycle regulation, DDR, mitochondrial physiology, metabolism, and ROS production (89). For example, phosphorylated BCL-2 has an anti-oxidant effect in correlation with retarded G1/S cell cycle transition (90). BCL-xL expression prevents TNF-α-stimulated ROS production either by stabilizing ΔΨm (91) or by regulating ROMO1, a modulator of ETC complex III for mitochondrial ROS release to the cytosol (92). Here, we demonstrate that BLM-s plays a non-apoptotic role in regulating adult hippocampal neurogenesis by modulating intracellular ROS levels in adult DG NSCs/NPCs through its involvement in DNA damage repair, mitochondrial biogenesis, and bioenergetics. In summary, BLM-s deficiency serves as a cell-intrinsic cue that primes adult DG NSCs/NPCs in a molecular milieu simulating higher ROS with quiescence status, which causes a decline in adult hippocampal neurogenesis linked with depressive behavior in *Blm-s*^-/-^ mice. Thus, depression-prone genetic liability such as BLM-s may act less through a single “depression gene” and more through a network-level vulnerability in which cell-cycle progression, DDR, mitochondrial bioenergetics, and ROS-dependent signaling jointly determine whether AHN collapses into reduced neurogenesis and mood-related circuit dysfunction.

## Materials and Methods

A detailed description of Materials and Methods is provided in the SI Appendix.

### Mice

All experiments with mice were performed in accordance with the guidelines for the Care and Use of Laboratory Animals and were approved by the National Taiwan University College of Medicine and the College of Public Health Institutional Animal Care and Use Committee (NTUMC IACUC# 20210358) and Academia Sinica Animal Care and Use Committee (IACUC_24-10-2313). *Blm-s* knockout mice (*Blm-s^-/-^* mice) (34) and *Blm-s^lox/lox^* mice were generated by the Transgenic Mouse Models Core (TMMC in NTUMC, Taiwan). Neural progenitor-specific *Blm-s* knockout (*Blm-s*-CKO) mice (*Gli1::CreER^T2^;Blm-s^lox/lox^;Rosa26R-CAG::tdTomato*) were generated by crossing *Blm-s^lox/lox^* mice with both *Gli1::CreER^T2^* (Jackson Lab) and *Rosa26R-CAG::tdTomato (Ai14)* mice (Jackson Lab).

### Generation of AHNPCs from mouse dentate gyrus

AHNPCs were generated and maintained following the protocol described in Vafaeva et al. (42). Dentate gyrus from 3-month-old mice was dissected, dissociated, and seeded on a coated plate in NPC Maintenance Medium (NMM) (Neurobasal medium with B27 without vitamin A supplement, 0.5 mM glutamine, and 1× Anti-Anti, 20 ng/mL EGF, and 20 ng/mL bFGF). After reaching confluence, progenitor cells were detached with Accutase and seeded on an uncoated plate to form the neurosphere. The neurospheres were subsequently frozen in Cryo-SFM and stored in liquid nitrogen until further use. Prior to experiments, the frozen AHNPCs were thawed and plated on a coated plate. The cells were maintained under proliferating conditions in NMM. To induce cellular quiescence, AHNPCs were treated with 20ng/ml of BMP-4 for 72 hours. Quiescence induction was evaluated by examining expression of neuronal progenitor cell markers (Sox2, Gfap, and Nestin) and proliferation-related markers (Mcm2 and Cdk4). After treatment, we collected cells for subsequent analyses, including cell morphology, gene expression, immunofluorescence staining, and cell-cycle distribution.

### Bulk RNA-seq and data analysis

RNA quality and quantification were assessed using an Agilent 2100 Bioanalyzer. The mRNA sequencing libraries were prepared using the SureSelect XT HS2 RNA Kit and automated with the Agilent NGS Bravo system (Agilent). Paired-end 150-cycle sequencing was performed using a NovaSeq X 25B Flow Cell on the Illumina NovaSeq X Plus instrument. FASTQ sequence read files were aligned and quantified with sequence- and GC-bias correction (mean fragment length 300 bp, standard deviation 50 bp). Quantification files containing estimated TPM were imported into R using DESeq2 v.1.28.1. Correction was applied to the data, and only genes with >4 TPM on average were retained for analysis. The bulk RNA-seq data analysis is detailed in SI Appendix.

### Data and materials availability

The raw sequence data reported in this manuscript have been deposited in the GEO repository (GSE353639). All materials are included in the SI Appendix, Supporting Tables S1 and S2.

## Acknowledgments

This project is supported by Taiwan NSTC (Grant No. MOST110-2320-B-002-014-MY3) and the ‘Center of Precision Medicine’ from the featured area research center program within the framework of the Higher Education Sprout Project by the Ministry of Education (NTU-108L9014) granted to P-H Huang, and by Academia Sinica grant: AS-GCP-113-L02 to H-J Cheng.

## Author Contributions

Conceived and designed the experiments: P-H Huang and H-J Cheng. Performed the experiments: H-R Lo, Y-F Hung, and C-S Kuo. Data analysis: H-R Lo, Y-F Hung, C-S Kuo, C-Y Huang, and P-H Huang. Supervised and wrote the paper: P-H Huang and H-J Cheng.

## Supporting Information for

### Materials and Methods

#### BrdU injection

All mice were injected with BrdU 75 mg/kg i.p. (intraperitoneal) once daily for 4 consecutive days, followed by housing in the home cage with two other mice from the same litter for either 1 day, 11 days, or 26 days before being sacrificed. For each experimental time point, at least four animals for each genotype (i.e. the KO mice, n>= 4; the wildtype control, n>= 4) were used for BrdU immunohistochemistry. Because BrdU labeling produces a gradient in amount and intensity in dividing cells, we considered nuclei BrdU-positive only if their labeling exceeded the background to avoid sampling bias. We analyzed every tenth section throughout the rostral-caudal extent of the hippocampus, and normalized the number of BrdU+ cells to the volume of the dentate gyrus.

### Immunofluorescence, confocal, and epi-fluorescence microscopy imaging

Animals were anesthetized with carprofen (5mg/kg, s.c.) and intracardially perfused with 10 ml 1% heparin followed by 100 ml 4%PFA in PBS. The brain was then dissected out and post-fixed with 4% PFA overnight at 4°C. For cryosectioning, the fixed brain was cryo-protected with 30% sucrose solution, embedded in Tissue Tek OCT (Sakura Finetek), and sliced either coronally or sagittally at 14 µm using a cryostat (Leica). For vibratome sectioning, the brains were coronally sliced at either 100 or 200 µm with a Leica VT1000S vibratome (Leica). Slices were permeabilized with blocking solution containing 0.3% Triton X-100 and 3% goat serum in PBS for 1 h at room temperature and then incubated with indicated primary antibodies overnight at 4°C (See Supporting Table S1), followed by fluorescently conjugated secondary antibodies (1:1000, Invitrogen) for 1 h at room temperature with H33258 (1:1000, Invitrogen) for nuclear staining. Images were acquired using a confocal microscope (LSM800; Carl Zeiss) with a 20x/40x/60x objective lens or an epifluorescence microscope with 20x/40x objective lens; all image settings were kept constant across the same batch of experimental groups.

#### Tail-suspension test (TST)

Mice with adhesive tape attached to the tip of the tail were first placed in the home cage for 5-min habituation, then suspended by the tail for 6 minutes. Immobility behavior (defined as the absence of all movements except those required for respiration) was videotaped, and two observers independently analyzed the total immobility duration.

#### RNA extraction and RT-qPCR

Total RNA was extracted from neurospheres using TRIzol reagent (Invitrogen), followed by DNase I digestion for 30 min at 37°C to remove contaminating DNA. The RNA was precipitated with sodium acetate and alcohol, then washed with 75% alcohol for cleanup. The RNA samples were stored at −80°C until qPCR and bulk RNA-sequencing. Reverse transcription (RT) was carried out using the Transcriptor First Strand cDNA Synthesis kit (Roche) with an oligo(dT)18 primer. Real-time PCR assays were performed using the LightCycler 480 system and SYBR Green I Master reagent (Roche). All primers were designed using the Roche Assay Design Center, with the sequences detailed in Supporting Table S2.

#### Cell cycle analysis

The neurosphere cells were collected after Accutase treatment and washed once by centrifugation in 1X phosphate-buffered saline (PBS) at 1500 rpm for 5 minutes. Then, 1×10^6^ cells were permeabilized with 1 mL of ice-cold 70% ethanol (overnight, 4°C). Following one wash with PBS and 0.25% Triton X-100 (PT buffer), the cells were stained in 200 µl of PT buffer for 30 minutes at room temperature in the dark with 0.5 ug Alexa Fluor 488 mouse anti-Ki67 antibody. After 30 min of incubation and one wash with PT buffer, the cells were stained in 200 µl of PT buffer with 10 µg of 7-AAD for 30 min at room temperature. After staining, the cells were washed once with PBS, centrifuged at 1500 rpm for 5 minutes, and resuspended in 300 µl of PBS. Samples were analyzed on a BD FACSymphony A3 flow cytometer. The green fluorescence was collected after passing through a 515/20 nm band pass (BP) filter. 7-AAD emission was collected after passing through a 610/20 band pass (BP) filter.

#### γH2AX staining and quantification

DNA damage-associated signaling was assessed by immunofluorescence staining of phosphorylated histone H2AX (γH2AX). AHNPCs derived from WT and *Blm-s* KO mice were fixed in 4% paraformaldehyde for 10 min at room temperature, permeabilized with 0.2% Triton X-100, and blocked with 5% BSA and 0.05% Tween-20 in PBS for 1 hour at room temperature. Cells were incubated with anti-γH2AX (Ser139) antibody (1:200 dilution) overnight at 4°C, followed by Alexa Fluor 488-conjugated secondary antibody (1:200 dilution, 1 h at room temperature). Nuclei were counterstained with DAPI. Images were acquired using a Zeiss LSM 980 confocal microscope equipped with an Airyscan detector and a 63× oil-immersion objective under identical acquisition settings across experimental groups. Quantification was performed using Imaris software (Oxford Instruments). Three-dimensional surface objects were generated from γH2AX fluorescence signals using the surface module. The Imaris Surfaces module’s Train function was used to classify segmented objects as γH2AX-positive or γH2AX-negative. Representative surface objects were manually assigned to positive and negative classes to train the machine learning-based classifier, using fluorescence intensity characteristics to distinguish γH2AX-positive signals from background or nonspecific fluorescence. γH2AX-positive surfaces were quantified for object volume within DAPI-defined nuclear regions of interest (ROIs). Measurements were expressed on a per-nucleus basis and compared between experimental groups.

#### Mitochondrial membrane potential assays

AHNPCs were seeded at a density of 1.5×10^5^ cells per well in a 12-well plate at 37°C overnight. Mitochondrial membrane potential was assessed using both TMRM and JC-1 dyes. Cells were incubated with 25 nM TMRM for 30 min at 37°C or with 2 µM JC-1 for 30 min at 37°C in Neurobasal medium minus Pheno Red. 0.5 ug/mL Hoechst33342 was added at the last 10 minutes for cell number counting. As a depolarization control, FCCP (10 µM, 10 min) was added prior to staining. Live-cell imaging and fluorescence signal intensity detection were performed using a high-content imaging system (ImageXpress Confocal HT.ai High Content Imaging System).

#### Mitochondrial mass quantification

AHNPCs were seeded at a density of 1.5×10^5^ cells per well in a 12-well plate at 37°C overnight. To assess mitochondrial content, cells were incubated with 0.5 ul of Mito Tracker Green FM dye for 30 min at 37°C in Neurobasal medium minus Pheno Red. 0.5 ug/mL Hoechst33342 was added in the last 10 minutes for cell number counting. Live-cell imaging and fluorescence signal intensity detection were performed using a high-content imaging system (ImageXpress Confocal HT.ai High Content Imaging System).

#### Measurement of intracellular ATP levels

Intracellular ATP levels were measured using the CellTiter-Glo Luminescent Cell Viability Assay according to the manufacturer’s instructions. AHNPCs derived from WT and *BLM-s* KO mice were seeded into opaque-walled 96-well plates and maintained under proliferative conditions. For antioxidant treatment, cells were incubated with N-acetyl-L-cysteine (NAC; 5mM) or apocynin (0.5mM) for 2 h before ATP measurement. Untreated cells served as controls. Following treatment, the CellTiter-Glo reagent was added to each well at a volume equal to that of the culture medium. The plate was mixed for 2 min to induce cell lysis and incubated at room temperature for 10 min to stabilize the luminescent signal. Luminescence was measured using an Enspire Multimode Plate Reader (Enspire Alpha 2300, PerkinElmer).

#### Seahorse analysis

Mitochondrial respiration was assessed using the Seahorse XF Cell Mito Stress Test. AHNPCs were seeded at 2 × 10⁴ cells per well in XF96 cell culture plates pre-coated with poly-L-ornithine and laminin and cultured overnight. Oxygen consumption rate (OCR) was measured under basal conditions and following sequential addition of oligomycin (1.5 µM), FCCP (3 µM), and rotenone/antimycin A (0.5 µM each). We calculated parameters including basal respiration, ATP-linked respiration, maximal respiration, and spare respiratory capacity using Agilent Wave software. Data were normalized to total cell number (quantified by Hoechst nuclear staining). Mitochondrial-independent glycolytic activity was assessed using the Seahorse XF Glycolytic Rate Assay Kit following the manufacturer’s protocol. Assays were performed on a Seahorse XF24 Analyzer with sequential injections of rotenone/antimycin A (0.5 µM each) and 2-deoxy-D-glucose (50 mM). Extracellular acidification rate (ECAR) and oxygen consumption rate (OCR) were recorded, and glycolytic proton efflux rate (glycoPER) was calculated using Wave software (Agilent).

#### Lipid peroxidation assay

Lipid peroxidation was measured using the Image-iT Lipid Peroxidation Kit according to the manufacturer’s instructions. Briefly, cells were incubated with 10 µM lipid peroxidation sensor for 30 min at 37°C. Following staining, cells were washed twice with 1X HBSS without calcium and Magnesium and immediately analyzed by a high-content imaging system (ImageXpress Confocal HT.ai High Content Imaging System). The oxidized (green, emission 510 nm) and reduced (red, emission 590 nm) signals were measured, and the fluorescence intensity ratio was calculated as an index of lipid peroxidation. For the antioxidant assay, AHNPCs were pre-treated with 5mM NAC for 2 hours. For NOX inhibition, 500 µM apocynin, 10 µM VAS2870, 10 µM GKT 137381, or 10 µM DPI were added for 2 hours. Fresh NAC or apocynin was added every hour to compensate for its short half-life before oxidative stress induction. As an oxidative stress control, 100µM cumene hydroperoxide was added and incubated at 37°C for 1.5 hours prior to staining.

#### MitoSOX assay

Mitochondrial superoxide production was assessed using MitoSOX Red according to the manufacturer’s instructions. To induce superoxide, cells can be pre-incubated with 30 uM Mito PQ for 18 hours. After MitoPQ incubation, cells were incubated with 500 nM MitoSOX Red for 30 min at 37°C. After staining, cells were washed twice with 1X HBSS containing calcium and Magnesium and immediately analyzed using a high-content imaging system (ImageXpress Confocal HT.ai High Content Imaging System).

### Senescence-associated β-galactosidase staining and quantification

Cellular senescence was assessed using a Senescence Detection Kit according to the manufacturer’s instructions. AHNPCs were fixed and incubated with SA-beta-gal staining solution at 37°C without CO2 until blue staining developed. After staining, cells were washed with PBS, and nuclei were counterstained with Hoechst 33342 dye and analyzed using a high-content imaging system (ImageXpress Confocal HT.ai High Content Imaging System). High-content imaging was performed to quantify SA-beta-gal staining intensity and area. Hoechst fluorescence was used for nuclear segmentation and identification of individual cells, while bright-field images were acquired to detect SA-beta-gal-positive staining. Results were expressed as mean SA-beta-gal staining intensity and positive area per cell.

#### Yeast two-hybrid interaction assay

A Matchmaker LexA two-hybrid system was used for yeast two-hybrid screening (Clontech/Takara). The bait was constructed by fusing the full-length of *Blm-s* generated by PCR to the DNA-binding domain region of the pBTM116 vector. The prey was a pre-constructed adult mouse cDNA library in the pACTII vector. Co-transformation was performed into the strain *Saccharomyces cerevisiae* L40 and 2 × 10^6^ yeast transformants were screened for growth in the absence of leucine, tryptophan, histidine, lysine, uracil and for β-galactosidase activity. Plasmid DNA recovered from the galactosidase-positive clones was then sequenced.

#### Western blot and co-immunoprecipitation

For Western blot, cells were lysed with Laemmli buffer. The proteins were separated by SDS-PAGE and then transferred to PVDF membranes. The membranes were incubated with primary and then secondary antibodies. After development in Immuno-Blot Western Chemiluminescent HRP substrate for 1 minute, images were acquired using Cytiva Amersham ImageQuant 800 and analyzed with Cytiva ImageQuant TL software. For co-immunoprecipitation (IP), HEK293T cells were co-transfected with Nrf1-FLAG and BLM-s-GFP and then lysed with co-IP lysis buffer (10 mM Tris-HCl at pH 8, 150 mM NaCl, 1mM EDTA, 0.5% NP-40, cOmplete™ EDTA-free Protease Inhibitor Cocktail, and PhosSTOP™). After centrifugation, the supernatants were incubated with anti-Nrf1 or anti-GFP antibodies and then with agarose beads. After washing and boiling, the supernatants were subjected to Western blot.

#### Quantification and statistical analysis

Image analysis of γH2AX foci and mitochondrial colocalization parameters was performed using Imaris software. Seahorse data were analyzed with Agilent Wave software. The fluorescence intensity from high-content imaging was analyzed by MetaXpress software. Statistical analyses were performed using GraphPad Prism 9. Behavioral tests were analyzed using one-way, two-way, or two-way repeated measures ANOVAs followed by Tukey post hoc tests. For two-group comparisons, unpaired two-tailed Student’s t-tests were used. For experiments involving more than two groups, two-way ANOVA followed by Tukey’s post hoc test was applied. Sample size was chosen based on the literature, without arbitrarily excluding data points from statistical analyses. All experiments were independently repeated, and results were presented as mean ± SEM.

#### Structural modeling of BLM-s/Nrf1 protein complex

Structural modeling of Nrf1 homodimers complexed with BLM-s was performed using the publicly available AlfaFold3 repository (1) combined with molecular graphics and analysis performed with UCSF Chimera (2).

#### Bulk RNA-seq data analysis

##### Input data and sample selection

Gene-level raw count data and the corresponding sample metadata were imported into Python. Analyses were restricted to actively proliferating adult hippocampal neural precursor cells (AHNPCs) derived from 3-month-old wild-type and *Blm-s* knockout (KO) mice, comprising four WT and three KO biological replicates. Each sample was derived from a different mouse. Genes with a total count of zero across the imported count matrix were removed before sample subsetting. Count values were rounded to the nearest integer and converted to integer format before model fitting.

##### Normalization and differential expression analysis

Differential expression analysis was performed using PyDESeq2 version 0.5.4, a Python implementation of the DESeq2 framework (3, 4). A negative-binomial generalized linear model was fitted with genotype as the sole design factor (∼ group). Library-size normalization used the default median-of-ratios size-factor estimation (5). Gene-wise dispersion estimation, fitting of the mean–dispersion relationship, dispersion shrinkage, and estimation of model coefficients were performed through the deseq2 workflow with default settings, including a parametric dispersion fit.

The contrast was specified as KO versus WT. Positive log₂ fold changes therefore indicated higher expression in KO samples, whereas negative values indicated higher expression in WT samples. Differential expression was evaluated using two-sided Wald tests against a null log₂ fold change of zero. Default Cook’s distance filtering (3, 6) and independent filtering (7) were retained, and Benjamini Hochberg-adjusted P values (8) were obtained from the PyDESeq2 results table. No additional log-fold-change shrinkage step was applied.

After model fitting, genes with baseMean ≥ 10 were retained for downstream interpretation and gene ranking. The baseMean represents the mean size-factor-normalized count across the seven analyzed samples. Differentially expressed genes were identified for exploratory analysis using a nominal Wald-test P value < 0.05 and an absolute log₂ fold change > 1. This nominal P-value criterion differed from both the adjusted P values reported by PyDESeq2 and the display thresholds used for the volcano plot.

### Volcano plot

The volcano plot was generated using sanbomics.plots.volcano (sanbomics version 0.1.0) (9), with log₂ fold change on the horizontal axis and −log₁₀ of the nominal Wald-test P value on the vertical axis. The p-value column of the PyDESeq2 results was supplied to the plotting function. The default display thresholds of log₂ fold change = −0.75 and +0.75 and nominal P = 0.05 were used; these thresholds were indicated by dashed lines. Upregulated and downregulated points were shown in red and blue, respectively, with the remaining points shown in gray. Gene labels were supplied from the Symbol field. These plotting thresholds were used for visual presentation and were separate from the exploratory gene-selection criterion described above. The gene-level Vps50 entry, corresponding to the locus genetically modified to generate the *Blm-s* knockout, was omitted from this plot to focus the visualization on transcriptional responses outside the targeted locus.

### Pre-ranked gene set enrichment analysis

Gene set enrichment analysis (GSEA) was performed using the prerank function in GSEApy version 1.1.13 (10, 11). Genes passing the baseMean filter and having a nonmissing Wald statistic were ranked in descending order of that statistic. Duplicate gene symbols were removed by retaining the first entry in the sorted list, then converting symbols to uppercase to match the gene sets. The ranked list included all retained genes with an available statistic, irrespective of their individual P-values or fold-change magnitudes. Positive normalized enrichment scores (NES) indicated enrichment toward the KO-associated end of the ranking, and negative NES indicated enrichment toward the WT-associated end.

Functional analyses used the Gene Ontology (GO) Biological Process, Cellular Component, and Molecular Function collections (12, 13), the KEGG_2019_Mouse library (14), and custom ROS-associated gene sets. The named GO and KEGG collections are distributed through Enrichr (15). Preranked GSEA used a weighted enrichment statistic (weight = 1), 1,000 gene-set permutations, four threads, and a random seed of 6. GO analyses used min_size = 5 and max_size = 5,000, whereas the KEGG analysis retained the default min_size = 15 and max_size = 500. These size limits applied to the number of gene-set members overlapping the ranked list.

Enrichment results were summarized by enrichment score (ES), NES, nominal enrichment P value, and GSEA false discovery rate (FDR) q value. KEGG dot plots were filtered at FDR q < 0.05. Selected enrichment curves displayed the running enrichment score and the positions of gene-set members along the ranked list. In Figure 6C, dot position represented NES and color represented −log₁₀(FDR q value). Dot size represented the GSEApy hit ratio: the proportion of matched gene-set members contributing to the leading-edge subset. Gene-set FDR values were distinguished from the gene-level adjusted P values produced by PyDESeq2.

### Enrichment-map networks

GO enrichment results were filtered at FDR q < 0.05, and the top 30 terms in the relevant enrichment direction were considered using GSEApy enrichment_map (top_term = 30). Terms were then selected by biological theme to generate the negatively enriched DNA-related network in Figure 6D and the positively enriched mitochondrial network in Figure S6A. Following the enrichment-map visualization framework (16), networks were constructed using the GSEApy enrichment_map output (10) and NetworkX (17), with each node representing a selected GO term. For preranked GSEA results, edges were constructed from overlap between the leading-edge gene lists of the connected terms. An edge was present when at least one leading-edge gene was shared. Edge width was proportional to the Jaccard coefficient, defined as the size of the intersection divided by the size of the union of the two leading-edge gene lists. Networks were arranged using a ForceAtlas2 layout (18). The networks summarized relationships among enriched gene sets based on shared genes; they did not represent experimentally measured protein–protein interactions.

### Gene-expression heatmaps

Expression heatmaps were generated from selected subsets of leading-edge genes identified by GSEA for DNA repair, DNA replication and G1-to-S phase regulation, RNA stability and processing, and mitochondrial respiration (Figures 6E-F and S6B-C). Gene lists were matched to the expression matrix by gene symbol, and only genes present in the matrix were retained. Size-factor-normalized counts were obtained from the normed_counts layer of the fitted PyDESeq2 object and transformed as ln(1 + normalized count). For each gene, transformed values were centered on their mean across the seven samples and divided by their sample standard deviation to obtain row-wise z-scores. Heatmaps were drawn using seaborn (19) with row and column clustering disabled. Samples were displayed in a fixed order, with four WT samples followed by three KO samples; gene order followed the selected leading-edge subset. The color scale represented relative expression within each gene across samples.

### ROS-associated transcriptional signatures

Published hiROS, midROS, and loROS transcriptional signatures from Adusumilli et al. (20) were analyzed as custom gene sets. The supplied text files contained 1,023, 498, and 1,460 unique gene symbols for the hiROS, midROS, and loROS signatures, respectively, before intersection with the study ranking. Nonempty gene-symbol entries were imported and combined into a gene matrix transposed (GMT) file. These three gene sets were tested together against the same KO-versus-WT Wald-statistic ranking using GSEApy prerank, with min_size = 5, max_size = 5,000, four threads, and seed = 6; the default weight of 1 and 1,000 permutations were retained. All three signatures were displayed in Figure 6G to permit comparison of their enrichment directions and significance. For its color scale, −log₁₀(q + 10⁻¹⁰) was used to permit finite visualization of zero-valued permutation-based FDR estimates.

As a complementary analysis, gene lists describing the hiROS-to-midROS transition were obtained from Supplementary Table S4 of Adusumilli et al. (20). Genes downregulated during this transition (“drop.1.down”) represented genes expressed at higher levels in hiROS than in midROS cells, whereas upregulated genes (“drop.1.up”) represented genes expressed at higher levels in midROS than in hiROS cells. These lists were matched by gene symbol to the KO-versus-WT differential expression results after filtering for a DESeq2 baseMean ≥ 10. Matched genes were classified according to their KO-versus-WT log₂ fold change, with positive and negative values indicating higher expression in KO and WT samples, respectively. Entries without a matched log₂ fold-change value were excluded, and the numbers of matched entries in each directional category were presented in Figure 6H. No additional P-value or absolute log₂ fold-change threshold was applied to the KO-versus-WT results for this descriptive comparison.

### Pathways associated with Nrf1 targeting genes

Selected KEGG pathways associated with the Nrf1 target-gene analysis reported by Satoh et al. (21) were examined in the KO-versus-WT GSEA results. The displayed pathways included oxidative phosphorylation, Parkinson’s disease, RNA degradation, base excision repair, cell cycle, and spliceosome. Their enrichment statistics were obtained from the KEGG analysis of the full retained gene ranking described above. The Satoh et al. study provided the context for pathway selection and interpretation. Dot position represented NES, dot size represented the leading-edge hit ratio, and color represented −log₁₀ of the nominal GSEA P value, as indicated in the panel.

### Comparison of selected metabolic transcripts

For the selected glycolytic and related metabolic genes shown in Figure S6D, per-sample expression values were taken from the PyDESeq2 size-factor-normalized count matrix. Values were plotted on the normalized-count scale, labeled “DESeq2 normalized counts,” without the log transformation or row standardization used for the heatmaps. WT (n = 4) and KO (n = 3) samples, each representing a different mouse, were compared separately for each gene using two-sided Mann–Whitney U tests with exact P values calculated in GraphPad Prism version 9. These tests were separate from the negative-binomial Wald tests used in the transcriptome-wide analysis.

---

**Fig. S1.**
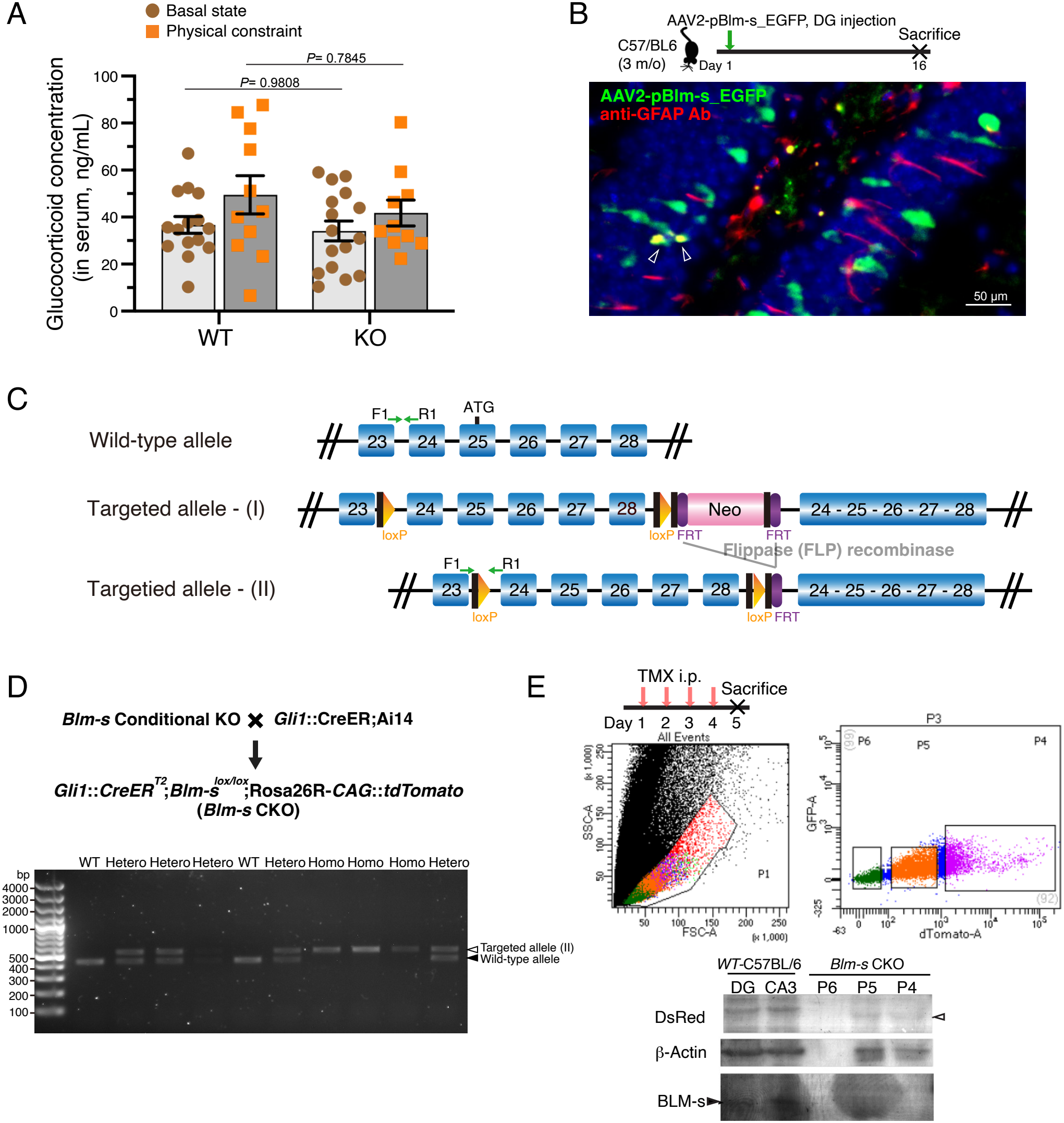
Stress hormone evaluation in *Blm-s* KO mice, *Blm-s* promoter-driven AAV reporter validation, and targeting strategy for *Blm-s* conditional knockout mice (*Blm-s* CKO) (Related to Fig. 2) **(A)** Serum glucocorticoid concentrations (ng/mL) measured under basal (non-stress) conditions or following acute stress induced by 20-minute physical constraint in WT and *Blm-s* KO mice. **(B)** Validation of AAV2-p*Blm-s*_EGFP reporter gene expression *in vivo*. Experimental timeline for stereotaxic injection of AAV2-p*Blm-s*_EGFP into the dentate gyrus (DG) of 3-month-old mice harvested 16 days post-injection. A confocal immunofluorescence micrograph demonstrates robust EGFP reporter expression driven by the *Blm-s* promoter, co-labeled with the neural stem cell marker GFAP in the DG SGZ. **(C)** Schematic diagram depicting the wild-type *Blm-s* allele, targeted allele- (I) containing loxP sites flanking exons 24–27 and an FRT-flanked Neo selection cassette, and targeted allele-(II) (floxed allele, *Blm-s^lox/lox^*) generated following Flippase (FLP) recombinase-mediated excision of the Neo cassette. The conditional knockout allele can be generated following Cre recombinase action. Primers F1 and R1 used for PCR genotyping are indicated. **(D)** Representative agarose gel electrophoresis of genomic DNA amplicons distinguishing wild-type (WT, ∼300 bp), heterozygous (Hetero, ∼300 bp and ∼400 bp), and homozygous floxed (Homo, ∼400 bp) genotypes across littermates. **(E)** Experimental design for inducible conditional knockout of *Blm-s* in Gli1-responsive NSCs/NPCs in *Gli1::CreER^T2^;Blm-s^lox/lox^;Rosa26R-CAG::tdTomato* (*Blm-s* CKO) mice. The schematic shows the schedule for tamoxifen injection (TMX, 75 mg/kg i.p. daily for 4 consecutive days) and tissue harvest. Flow cytometry dot plot (left) and density plot (right) showed FACS gating strategy used to isolate tdTomato+ DG NSCs/NPCs. Western blot showed selective depletion of BLM-s protein (∼22-25 kDa) in sorted tdTomato+ cells from *Blm-s* CKO DG tissue relative to WT controls. DsRed/tdTomato and β-actin serve as a protein positive control and a loading control, respectively.

**Fig. S2.**
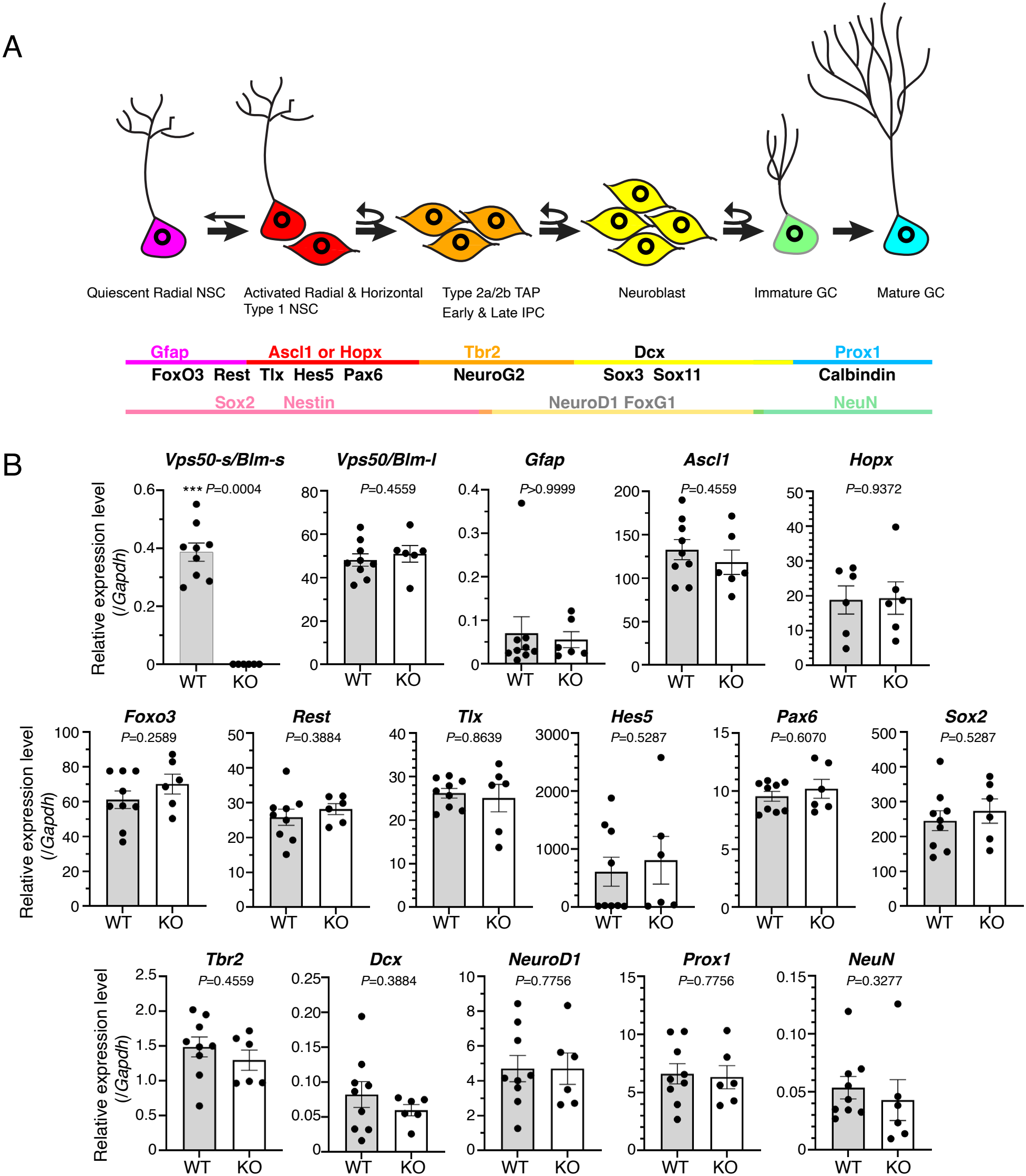
Gene expression analysis of AHNPCs derived from young adult WT and *Blm-s* KO mice (Related to Fig. 2 F-G, Fig. 3-6, and Fig. 7 A-B) (A) Schematic diagram summarizing the proliferation, differentiation and maturation stages of hippocampal adult neurogenesis. The corresponding stage-specific molecular markers are shown below. **(B)** Quantitative real-time PCR (qPCR) expression analysis of stage-specific cell markers normalized to *Gapdh* transcript in WT and *Blm-s* KO AHNPCs. Evaluated transcripts include *Vps50/Blm-l*, *Blm-s*, *Gfap*, *Hopx*, *Sox2*, *Nestin*, *Ascl1*, *Hes5*, *Rest*, *Pax6*, *Tlx*, *Tbr2*, *NeuroD1*, *Dcx*, *Prox1*, and *NeuN*. Data are presented as mean ± SEM. Statistical significance between WT and KO groups was determined using an unpaired two-tailed Student’s t-test, with exact P values indicated in the figure. ***, *P* < 0.001.

**Fig. S3.**
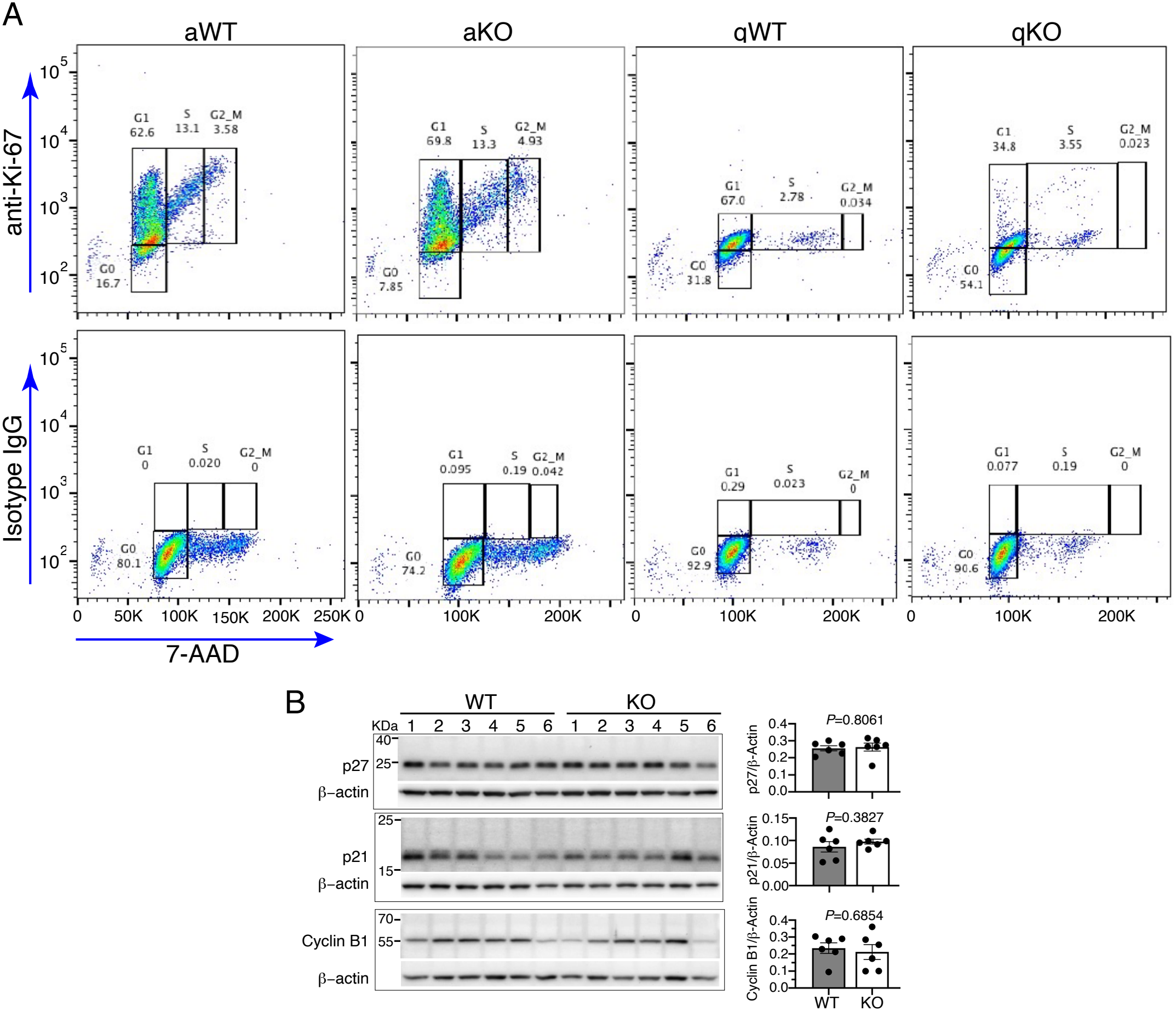
BLM-s loss impairs proliferation and cell cycle kinetics in AHNPCs (Related to Fig. 2 **F and G) (A)** Representative flow cytometric analysis of cell cycle distribution (G0/G1, S, G2/M phases) in WT and *Blm-s* KO AHNPCs. The experiments were performed in either actively proliferating cells (aWT and aKO) or quiescent cells (qWT and qKO), with quiescence induced by BMP-4 treatment. **(B)** Protein expression levels of the cell-cycle regulators p27, p21, and Cyclin B1 in WT and KO AHNPCs analyzed by Western blotting. Corresponding densitometric quantification of p27, p21, and Cyclin B1 protein levels was normalized to β-actin. Data are presented as mean ± SEM in bar graph. Statistical significance between WT and KO groups was determined using an unpaired two-tailed Student’s t-test, with exact P values indicated in the figure.

**Fig. S4.**
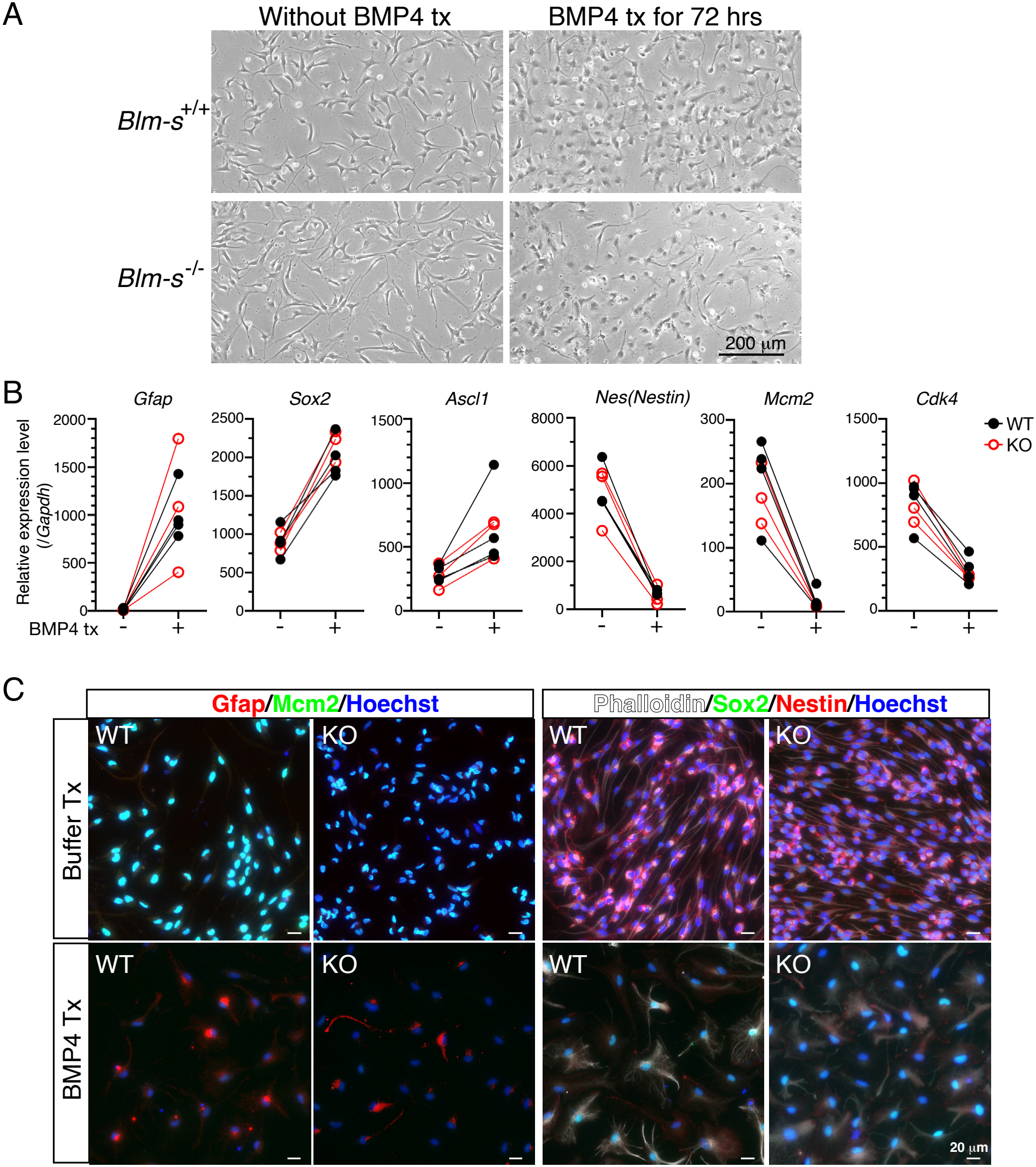
Characterization of morphological and molecular changes induced by BMP4 treatment of WT and KO- AHNPCs (Related to Fig. 2F and 4A**) (A)** Representative bright-field images of WT (*Blm-s*^+/+^) and KO (*Blm-s*^-/-^) AHNPCs under untreated proliferative conditions or under BMP4 treatment to induce quiescence. **(B)** Transcript levels of *Gfap*, *Sox2*, *Ascl1*, *Nestin*, *Mcm2*, and *Cdk4* in untreated and BMP4-treated WT and KO AHNPCs analyzed by RT-qPCR (normalized to *Gapdh* expression). **(C)** Representative immunofluorescence images of untreated and BMP4-treated WT and KO AHNPCs immunoreactive to Gfap, Mcm2, Sox2, and Nestin to illustrate changes in neural progenitor cell identity and proliferative status following BMP4-induced quiescence.

**Fig. S5.**
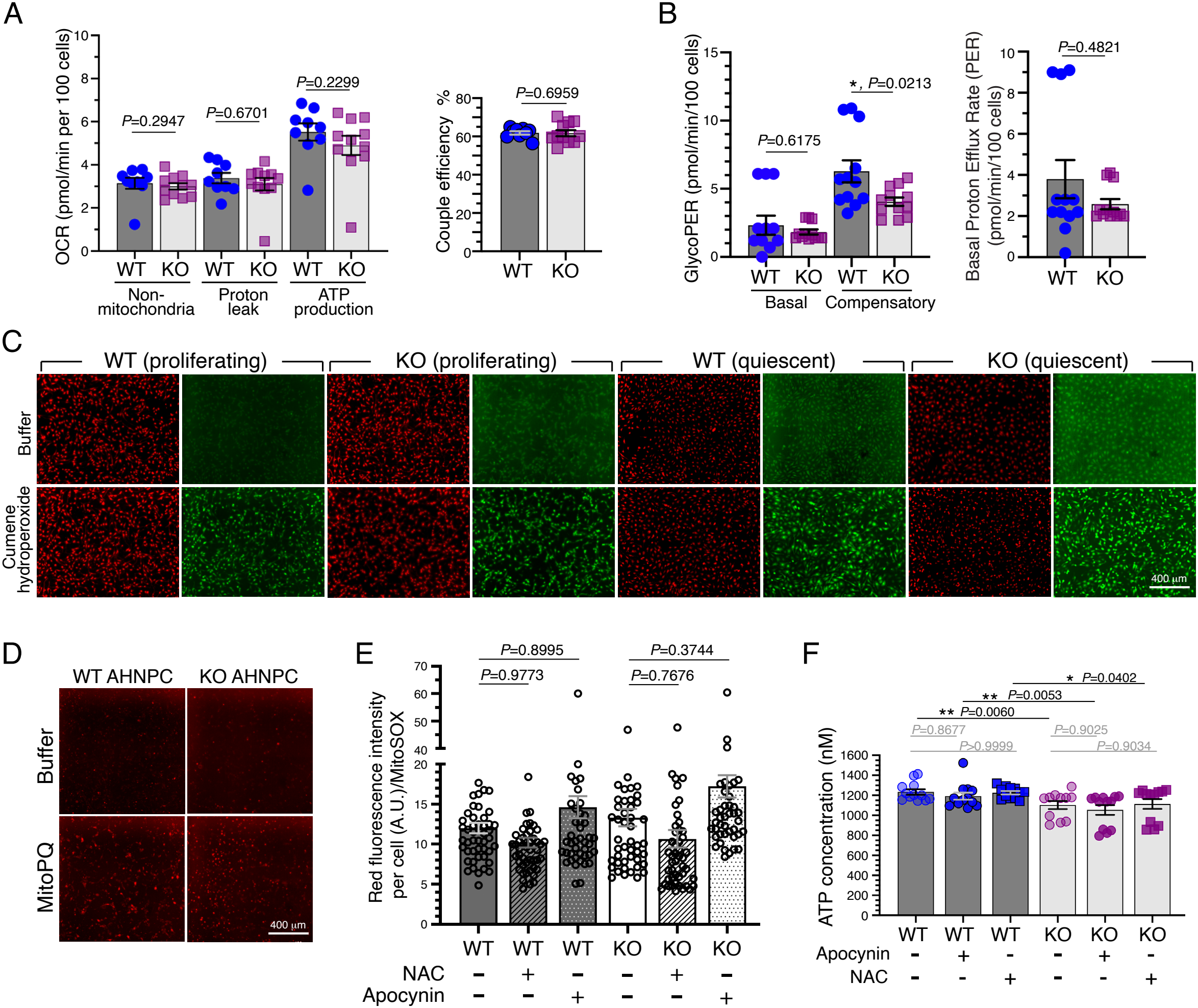
BLM-s deficiency alters mitochondrial bioenergetics, glycolytic function, and redox homeostasis in mouse AHNPCs (Related to Fig. 4**) (A)** Mitochondrial respiratory parameters in WT and KO AHNPCs assessed by Seahorse mitochondrial stress analysis. Non-mitochondrial respiration, proton leak, and ATP-linked respiration were quantified based on oxygen consumption rate (OCR). Mitochondrial coupling efficiency (%) was also compared between WT and KO cells. **(B)** Glycolytic function was evaluated by the Seahorse Glycolytic Rate Assay. Basal and compensatory glycolysis were quantified by the glycolytic proton efflux rate (glycoPER), and basal proton efflux rate (PER) was also compared between WT and KO cells. **(C)** Representative fluorescence images of lipid peroxidation in proliferating and BMP4-induced quiescent WT and KO cells, with or without cumene hydroperoxide treatment, were shown using the lipid peroxidation-sensitive red and green fluorescent signals. **(D)** Representative MitoSOX fluorescence images showed mitochondrial superoxide-sensitive red fluorescent signals in WT and KO cells with or without MitoPQ treatment. **(E)** The effects of apocynin or N-acetylcysteine (NAC) treatment on mitochondrial superoxide production in WT and KO cells determined by MitoSOX reagent analysis. **(F)** ATP levels in WT and KO cells following apocynin or NAC treatment were measured to evaluate the effects of anti-oxidant treatment on cellular energy production. Data are presented as mean ± SEM. Statistical significance was determined as indicated in the corresponding panels; *, *P* < 0.05; **, *P* < 0.01; ***, *P* < 0.001, and ****, *P* < 0.0001.

**Fig. S6.**
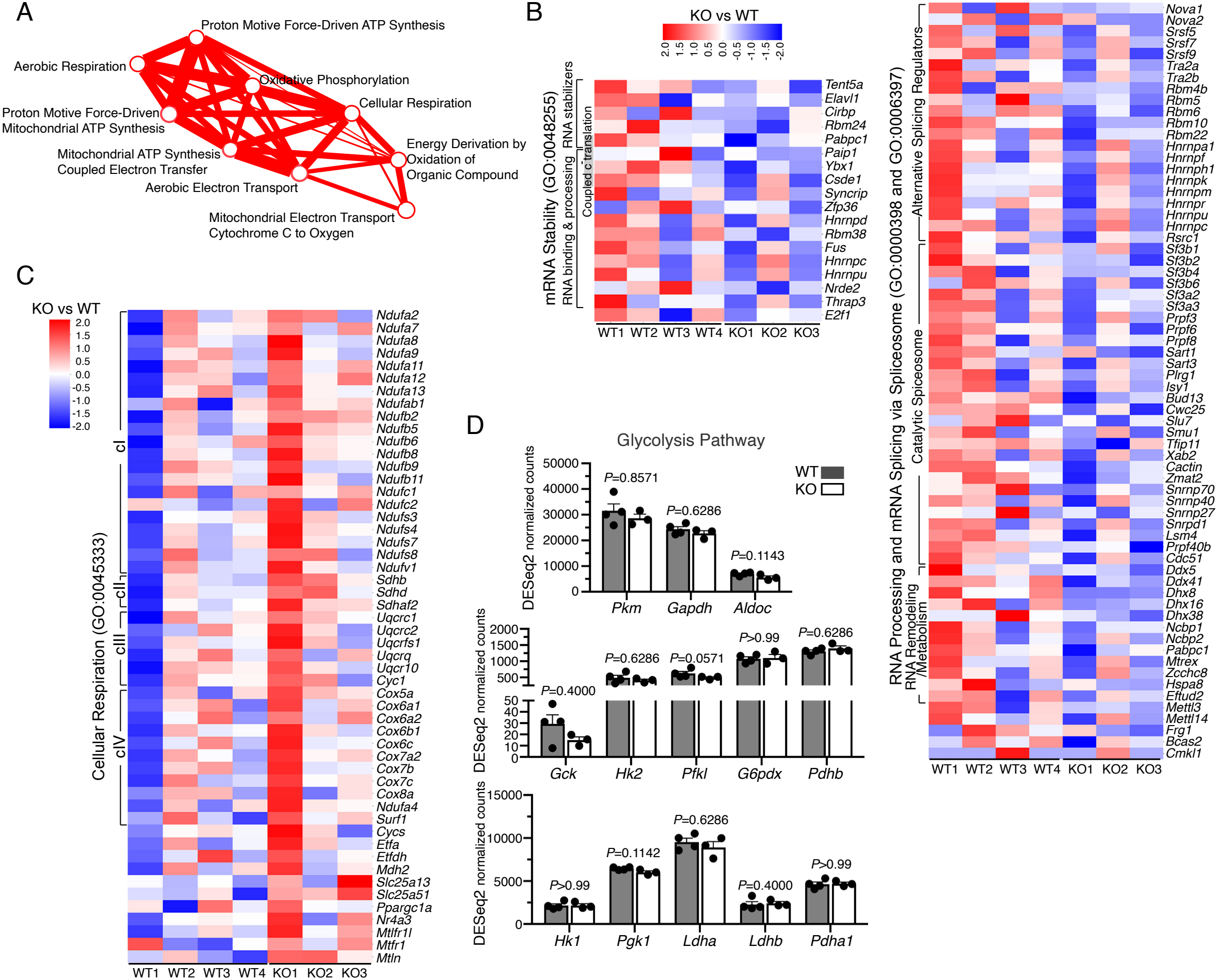
Transcriptional alterations in mitochondrial respiration, RNA processing, and the glycolysis pathway in BLM-s-deficient AHNPCs (Related to Fig. 6**) (A)** Enrichment map network of positively enriched Gene Ontology (GO) terms associated with mitochondrial respiration, electron transport, oxidative phosphorylation, and ATP synthesis in *Blm-s* KO versus WT AHNPCs. Nodes represent gene sets, and edge thickness reflects the extent of shared gene membership. Red color indicates positive enrichment in KO AHNPCs. **(B)** Heatmaps of selected genes involved in mRNA stability (Left) and RNA processing and spliceosome-mediated mRNA splicing (Right). Functional annotations identify groups involved in RNA stabilization, RNA binding and processing, alternative splicing regulation, spliceosome function, and RNA remodeling. **(C)** Heatmap of selected genes associated with cellular respiration, including components of mitochondrial respiratory chain complexes I-IV and additional mitochondrial metabolic and regulatory factors. In (**B**) and (**C**), rows represent genes and columns represent individual samples (n = 4 for WT and n=3 for KO). Log1p-transformed normalized expression values were scaled by row, with red and blue indicating relatively higher and lower expression (KO versus WT), respectively. **(D)** Expression levels of selected genes involved in glycolysis and related glucose and pyruvate metabolic pathways in WT and KO AHNPCs, expressed as DESeq2 normalized counts in bar graphs (shown as mean ± SEM) with each dot representing an individual sample (n= 4 for WT and n=3 for KO). Statistical comparisons were performed using the Mann–Whitney U test, with *P* values indicated above each comparison.

**Fig. S7.**
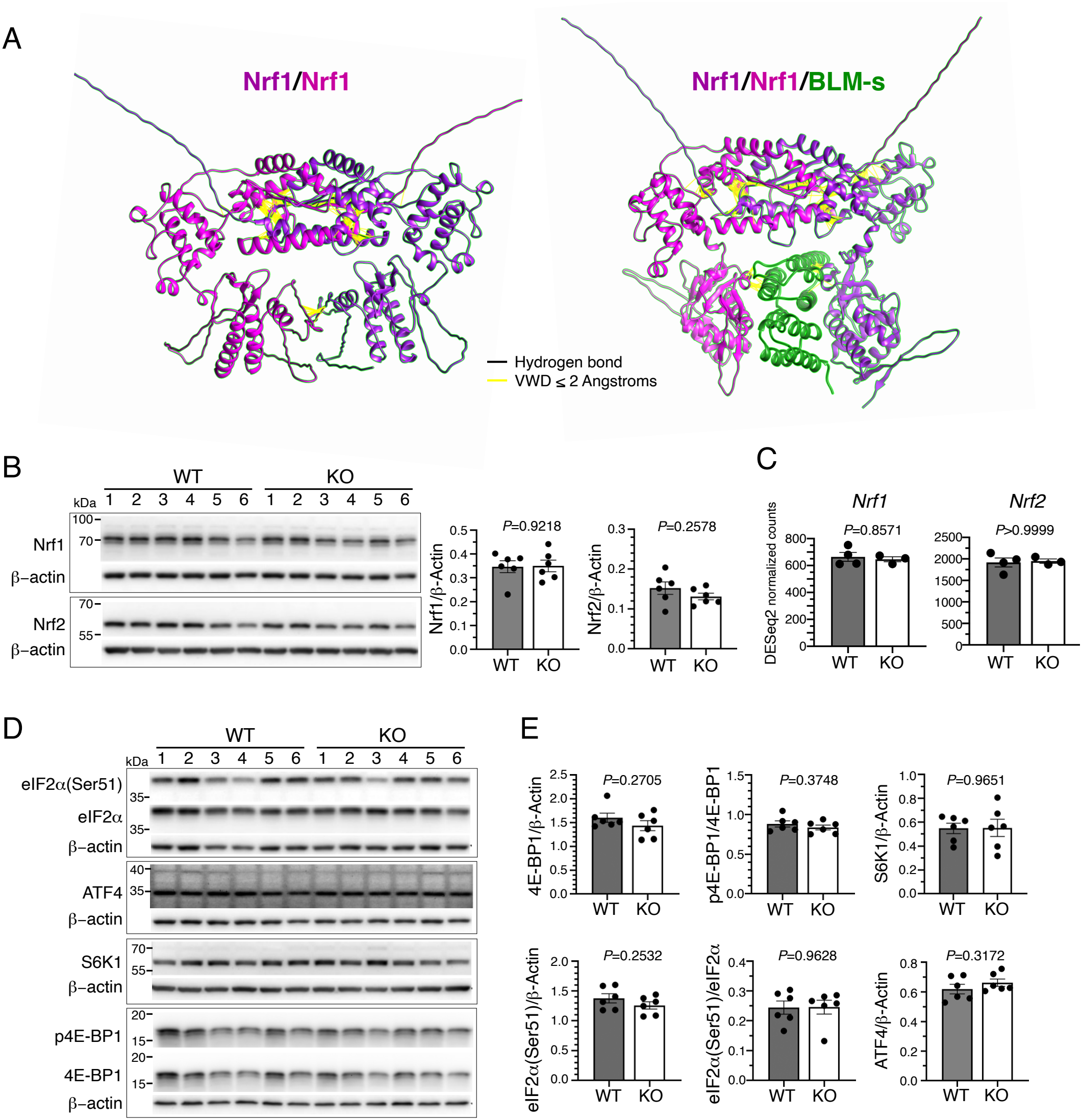
The predicted overall structure of Nrf1 homodimers complexed with BLM-s, whose deficiency caused no changes in either Nrf1 protein or its transcript levels and elicited a wild-type-comparable integrated stress response (Related to Fig. 7 **C-E) (A)** The predicted overall structure of the Nrf1 homodimers (Left) or the Nrf1 homodimers complexed with BLM-s (Right) modeled via AlphaFold3 and UCSF Chimera, version 1.20. The two Nrf1 monomers are colored in purple and magenta, respectively. BLM-s is colored in forest green. Yellow lines indicate the predicted atoms with VWD (Van der Waals Distance) overlap <= 2 Angstroms. Black lines indicate the predicted atoms with relaxed H-bond (hydrogen bond) constraints by 0.4 Angstroms and 20.0 degrees. **(B-C)** The expression levels of Nrf1 protein and transcript in WT and KO AHNPCs were assessed by Western blotting (**B**) and RNAseq (**C**). Bar graphs show mean ± SEM, with densitometry-quantified immunoblotting results normalized to β-actin (**B**) and RNAseq results expressed as DESeq2-normalized counts (**C**). Each dot represents an individual sample. Statistical comparisons were performed using an unpaired two-tailed Student’s t-test, with *P* values indicated above each comparison. (**D-E**) Protein levels of molecules involved in the integrated stress response, including phospho-eIF2a(Ser51), ATF4, S6K1, and phospho-4E-BP1, were analyzed by Western blotting (**D**). Densitometric quantification was performed to compare protein levels between WT and KO AHNPCs, with results presented in bar graphs showing the mean ± SEM (**E**). Each dot in the bar graphs represents an individual sample, and the statistical significance between WT and KO groups was indicated by exact P values assessed by an unpaired two-tailed Student’s t-test.

**Supporting Table S1:** Key resources table.

| **REAGENT or RESOURCE** | **SOURCE** | **IDENTIFIER** |
|---|---|---|
| **Antibodies** |  |  |
| Rabbit monoclonal anti-NDUFS1 (E4K3E) | Cell Signaling Technology | cst70264<br>RRID: AB_3086727 |
| Rabbit polyclonal anti-UACRFS1/RISP | Cell Signaling Technology | cst95231<br>RRID: AB_2922784 |
| Mouse monoclonal anti-COX IV (4D11-B3-E8) | Cell Signaling Technology | cst11967<br>RRID: AB_2797784 |
| Rabbit monoclonal anti-Hexokinase 1 [EPR10134(B)] | Abcam | ab150423<br>RRID: AB_2920536 |
| Mouse recombinant monoclonal anti-Hexokinase II [EPR20839] | Abcam | ab323242<br>RRID: N/A |
| Mouse monoclonal anti-Catalase (H-9) | Santa Cruz | Sc-271803<br>RRID: AB_10708550 |
| Rabbit polyclonal anti-SOD2/MnSOD | Abcam | ab13533<br>RRID: AB_300434 |
| Rabbit polyclonal anti-Glutathione Peroxidase 1 | Abcam | ab22604<br>RRID: AB_2112120 |
| Rabbit polyclonal anti-Peroxiredoxin 3/PRDX3 | Abcam | ab73349; RRID AB_1860862 |
| Rabbit monoclonal anti-TOMM20 [EPR15581-54] | Abcam | ab186735<br>RRID: AB_2889972 |
| Rabbit monoclonal anti-P27 Kip1 (D69C12) | Cell Signaling Technology | cst3686<br>RRID: AB_2077850 |
| Mouse monoclonal anti-Waf1/Cip1/CDKN1A p21 (F-5) | Santa Cruz | sc-6246<br>RRID: AB_628073 |
| Rabbit recombinant monoclonal anti-Cyclin B1 [EPR17060] | Abcam | ab181593<br>RRID: AB_2820245 |
| Rabbit monoclonal anti-β-actin | ABclonal | AC026<br>RRID: AB_2768234 |
| Rabbit monoclonal anti-NRF1[EPR5554(N)] | Abcam | ab175932<br>RRID: AB_2629496 |
| Rat monoclonal anti-DYKDDDDK Tag (L5) | BioLegend | Cat# 637301; RRID: AB_1134265 |
| Chicken polyclonal anti-GFP | Abcam | ab13970<br>RRID: AB_300798 |
| Rabbit monoclonal anti-γH2A.X (phospho S139) antibody [EP854(2)Y] | Abcam | ab81299<br>RRID: AB_1640564 |
| Alexa Fluor® 488 Mouse anti-Ki-67 | BD Pharmingen | Cat#561165; RRID: AB_10611866 |
| Rabbit monoclonal anti-LAMP1 [EPR21026] | Abcam | ab208943<br>RRID: AB_2923327 |
| Rabbit polyclonal anti-SOX2 antibody | Abcam | ab97959<br>RRID: AB_2341193 |
| Mouse monoclonal anti-MCM2 (E-8) | Santa Cruz | sc-373702<br>RRID: AB_10917436 |
| Mouse monoclonal anti-GFAP | BD Pharmingen | 556327<br>RRID: AB_396365 |
| Mouse monoclonal anti-Nestin, clone rat 401 | Merk Millipore | MAB353<br>RRID: AB_94911 |
| Rabbit monoclonal anti-NRF1[EPR5554(N)] | Abcam | ab175932<br>RRID: AB_2629496 |
| Goat polyclonal anti-GFP | Abcam | ab6673;<br>RRID: AB_305643 |
| Mouse hybridoma monoclonal GAL4 AD | TaKaRa Bio/ Clontech | 630402 |
| Rat monoclonal anti-BrdU | Bio-Rad | MCA6144<br>RRID: AB_609528 |
| Alexa Fluor® 488 AffiniPure™ Goat anti-Mouse IgG (H+L) | Jackson ImmunoResearch | 115-545-003<br>PRID: AB_2338840 |
| Alexa Fluor® 488 AffiniPure™ Goat anti-Rabbit IgG (H+L) | Jackson ImmunoResearch | 111-545-003<br>PRID: AB_2338046 |
| Alexa Fluor® 594 AffiniPure™ Goat anti-Mouse IgG (H+L) | Jackson ImmunoResearch | 115-585-003<br>PRID: AB_2338871 |
| Alexa Fluor® 594 AffiniPure™ Goat anti-Rabbit IgG (H+L) | Jackson ImmunoResearch | 111-585-003<br>PRID: AB_2338059 |
| Alexa Fluor<sup>TM</sup> 594 Goat-anti-Rat IgG (H+L) | ThermoFisher Scientific | A-11007<br>PRID: AB_10561522 |
| Goat anti-Mouse IgG (H+L) Secondary Antibody, HRP | ThermoFisher Scientific | 31430<br>PRID: AB_228307 |
| Goat anti-Rabbit IgG (H+L) Secondary Antibody, HRP | ThermoFisher Scientific | 31460<br>PRID: AB_228341 |
| Goat anti-Chicken IgY (H+L) Secondary Antibody, HRP | ThermoFisher Scientific | A16054<br>PRID: AB_2534727 |
| **Bacteria and Virus strains** |  |  |
| *Escherichia coli* strain: DH5α | Thermo Fisher Scientific | 18265017<br>RRID: WB_STRAIN: DH5alpha |
| AAV2*-pBlm-s*::GFP | Huang, *et al.,* 2022 (33) | N/A |
| **Chemicals, peptides, and recombinant proteins** |  |  |
| 7-AAD (7-Aminoactinomycin D) | Invitrogen | A1310 |
| N-Acetyl-L-cysteine | Abcam | ab143032 |
| MitoPQ, mitochondria-targeted redox cycler | Abcam | ab146819 |
| Apocynin | Selleck Chemicals | S2425 |
| Adenosine 5-triphosphate disodium salt hydrate | Sigma-Aldrich | SI-A6419 |
| GKT137831 | MedChemExpress | HY-12298 |
| VAS2870 | MedChemExpress | HY-12804 |
| FCCP | MedChemExpress | HY-100410 |
| Seahorse XF DMEM medium pH 7.4 | Agilent Technologies | 103575-100 |
| Seahorse XFe96/XF Pro FluxPak Mini | Agilent Technologies | 103793-100 |
| Mito Red | Sigma-Aldrich | 53271 |
| LysoTracker Green DND-26 | ThermoFisher Scientific | L7526 |
| Phalloidin labeling probe: Alexa Fluor plus 647 | Invitrogen | A30107 |
| Doxorubicin | Sigma-Aldrich | SI-D5220-1ML |
| X-α-Gal | TaKaRa Bio/ Clontech | 630462 |
| ProLong™ Gold Antifade Mountant | Invitrogen | P36930 |
| Hoechst33342 | Invitrogen | H3570 |
| Hoechst 33258 | Sigma-Aldrich | H3569 |
| poly-L-ornithine hydrobromide mol wt 30,000-70,000 | Sigma-Aldrich | SI-P3655 |
| Laminin Mouse Protein, Natural | Gibco | 23017015 |
| Recombinant Mouse BMP-4 Protein | R&D Systems | 5020-BP |
| Accutase | Innovative Cell | AT104 |
| Human EGF recombinant protein | Gibco | PHG0314 |
| Human FGF-basic (FGF-2/bFGF) recombinant protein | Gibco | 13256029 |
| Neurobasal<sup>TM</sup> Medium | Gibco | 21103049 |
| Neurobasal™ Medium minus pheno red | Gibco | 12348017 |
| B-27™ Supplement (50X), minus vitamin A | Gibco | 12587010 |
| GlutaMAX supplement (100X) | Gibco | 35050061 |
| Antibiotic-Antimycotic (100X) | Gibco | 15240062 |
| 5-Bromo-2’-deoxyuridine (BrdU) | Sigma-Aldrich | A6964 |
| EdU-Click-iT<sup>TM</sup> EdU Cell Proliferation Kit, Alexa Fluro<sup>TM</sup> 488 | ThermoFisher Scientific | C10337 |
| Heparin | MP Biomedicals | 0210193125 |
| Paraformaldehyde 16% aqueous solution | Electron Microscopy Sciences | EMS 15710 |
| EDTA-free Protease inhibitor cocktail | Sigma-Aldrich | 11 873 580 001 |
| Clarity Max Western ECL Substrate | BIO-RAD | 1705062 |
| **Critical commercial assays** |  |  |
| Seahorse XF Glycolytic Rate Assay Kit | Agilent Technologies | 103344-100 |
| Seahorse XF Cell Mito Stress Test Kit | Agilent Technologies | 103015-100 |
| Seahorse XFe96/XF Pro FluxPak Mini | Agilent Technologies | 103793-100 |
| Image-iT™ Lipid Peroxidation Kit, for live cell | Invitrogen | C10445 |
| MitoSOX™ Mitochondrial Superoxide Indicators, for live-cell imaging | Invitrogen | M36008 |
| JC-1 dye (Mitochondrial membrane potential probe) | Invitrogen | T3168 |
| Image-iT TMRM reagent | Invitrogen | I34361 |
| Mito Tracker Green FM | Invitrogen | M46750 |
| CellTiter-Glo Luminescent Cell Viability Assay | Promega | G7570 |
| **Deposited data** |  |  |
| Raw Sequence data | This study | GSE353639 |
| **Experimental models: Cell lines** |  |  |
| Wild-type mouse Adult Hippocampus Neuron Progenitor Cells (WT AHNPCs) | This study | N/A |
| *Blm-s* knockout mouse Adult Hippocampus Neuron Progenitor Cells (KO AHNPCs) | This study | N/A |
| HEK293T (Human embryonic kidney cell line) | ATCC | CRL-3216<br>RRID: SCR_018642 |
| COS-7 (Africa green monkey kidney fibroblast-like cell line) | ATCC | CRL-1651<br>RRID: CVCL_0224 |
| **Experimental models: Organisms/strains** |  |  |
| Mouse: C57BL/6JNarl | National Laboratory Animal Center (NLAC), Taiwan | RGD_1600108 |
| Mouse: *Gli1<sup>tm3(cre/ERT2)Alj</sup>*/J | The Jackson Laboratory | Strain #:007913<br>RRID:IMSR_JAX:007913 |
| Mouse: B6.Cg-*Gt(ROSA)26Sor<sup>tm14(CAG-tdTomato)Hze</sup>*/J | The Jackson Laboratory | Strain #:007914<br>RRID:IMSR_JAX:007914 |
| Mouse: *Blm-s*<sup>-/-</sup> (B6) | Huang *et al.,* 2022 (33) | N/A |
| Mouse: Gli1-Cre<sup>C/+</sup>; Ai14<sup>td/+</sup> | This study | N/A |
| Mouse: *Blm-s*<sup>f/f</sup>; Gli1-Cre<sup>C/+</sup>; Ai14<sup>td/+</sup> | This study | N/A |
| Yeast: Saccharomyces cerevisiae, Y2HGold (MATa) | TaKaRa Bio/ Clontech | Bait host strain #630498<br>RRID: SCR_011311 |
| Yeast: Saccharomyces cerevisiae, Y187 (MATα) | TaKaRa Bio/ Clontech | Prey/Library host strain #630457<br>RRID: SCR_011311 |
| **Recombinant DNA** |  |  |
| pCMV-Nrf1-Tag4C | This study | N/A |
| pCMV-Blm-s-EGFP-C2 | This study | N/A |
| pCMV-Tag 4C | Agilent Technologies | V011233 |
| pCMV-EGFP-C2 | TaKaRa Bio/ Clontech | 6083-1 |
| pBTM116/pLexA | Addgene | Plasmid #11342 |
| pACT2 | TaKaRa Bio/ Clontech | 638822 |
| Mouse Brain MATCHMAKER cDNA library | TaKaRa Bio/ Clontech | ML4008AH |
| **Software and algorithms** |  |  |
| Flow Jo | FLOWJO, LLC | V8 |
| MetaXpress High-Content Image Acquisition and Analysis Software (version 6.7.0.211) | Molecular Devices | https://www.moleculardevices.com/<br>RRID: SCR_016654 |
| Imaris | Oxford Instruments / Bitplane | https://imaris.oxinst.com/<br>RRID: SCR_007370 |
| Agilent Seahorse Wave Desktop Software (version 2.6.3.5) | Agilent Technologies | https://www.agilent.com/<br>RRID: RRID:SCR_024491 |
| UCSF Chimera, version 1.20 |  | https://www.rbvi.ucsf.edu/chimera) |
| AlphaFold3 |  | https://alphafoldserver.com |
| DESeq2 v.1.28.1 |  | https://github.com/thelovelab/DESeq2 |
| Gene Ontology Enrichment analysis |  | https://github.com/geneontology/go-site |
| KEGG |  | Genome.jp/kegg/ |
| DAVID Bioinformatics Resources |  | http://david.abcc.ncifcrf.gov/home.jsp |
| R |  | V3.5.1 |
| Prism | GraphPad | V9 |

**Supporting Table S2:**
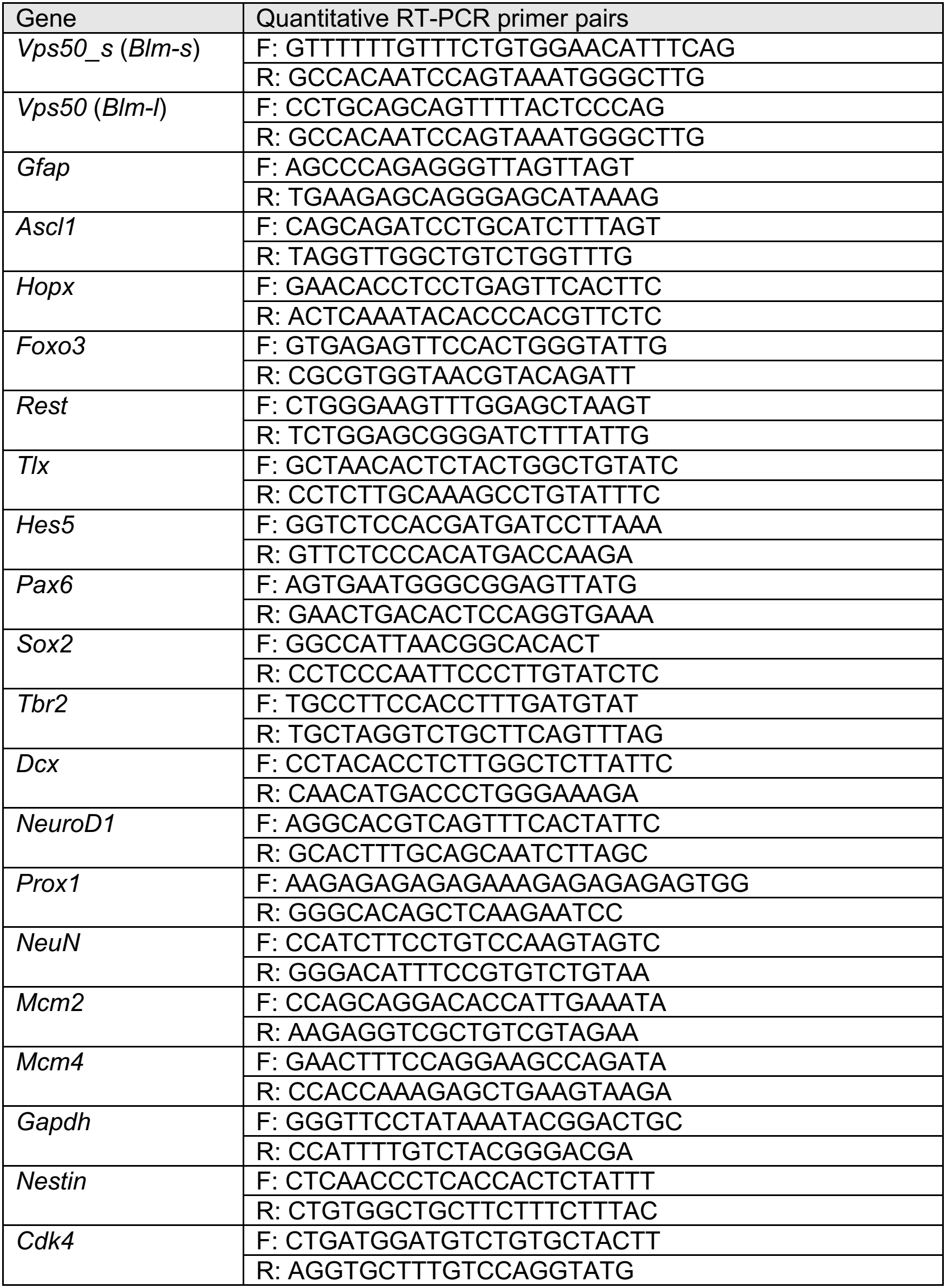
Oligonucleotides.

